# Insights into the functional and metabolic potential of *Methylobacterium symbioticum* SB0023/3 through integrated genomic and phenotypic analyses

**DOI:** 10.64898/2026.12.01.770245

**Authors:** Élisabeth Villard, Séverine Piutti, Aude Fauvet, Catherine Henault, Sophie Slezack

## Abstract

Incorporation of plant growth-promoting bacteria into agricultural practices is becoming increasingly common. *Methylobacterium symbioticum* SB0023/3, commercialized as the foliar biostimulant BlueN, is presented as an endophytic, free-living diazotroph that may provide an alternative nitrogen source to support crop productivity. Yet, its agronomic benefits under field conditions remain variable, with inconsistent effects on dry matter production and grain yield. Moreover, its capacity for biological nitrogen fixation remains controversial, as its N_2_-fixing ability was never experimentally demonstrated, and was recently challenged by genomic analyses. Whole-genome resequencing was used to reassess the genetic potential of SB0023/3 for nitrogen fixation. Genomic analyses revealed the absence of the essential *nifHDKENB* genes required for the biosynthesis and assembly of a functional nitrogenase complex. Further phylogenetic and synteny analyses supported the identification of two putative NifH-like proteins as subunits of dark-operative protochlorophyllide oxidoreductase (DPOR) and chlorophyllide *a* reductase (COR), consistent with previous findings. Accordingly, acetylene reduction assays performed in pure culture and *in planta* revealed no detectable nitrogenase activity. The newly resequenced genome of SB0023/3 was also screened for genes associated with other potential biofertilizing and biostimulants traits, revealing potential for phosphorus and sulfur mobilization, as well as for modulating plant hormonal balance through ACC deaminase activity and putative cytokinin biosynthesis. These findings replaced *M. symbioticum* SB0023/3 as a non-diazotrophic strain, with important implications for its agronomic applications. Instead, SB0023/3 strain exhibited alternative biofertilizing and biostimulant potential, whose actual contribution to plant performance remains to be assessed. This study highlights the importance of understanding the mechanisms of actions of bacterial inoculant to guide their appropriate agronomic use.

## Introduction

Over the past three decades, plant-associated bacteria have been widely investigated for their potential to positively influence plant nutrition and growth. Some bacteria can improve plant nutritional status by enhancing nutrient availability and acquisition (i.e., biofertilizing potential) [1], or modulate plant physiological processes involved in growth and development (i.e., biostimulant potential) [2]. Interest in these bacterial functional traits has further increased in response to growing concerns regarding the environmental footprint and economic costs of synthetic nitrogen (N) and phosphorus (P) fertilizers, which are widely used in industrial agriculture [3]. These negative impacts are largely due to the low use efficiency of nitrogen and phosphorus in agricultural systems [4–6]. Recently, You et al. [7] estimated in their meta-analysis that N recovery efficiency (NUEr) is less than 50%. The same observation has been made for phosphorus, with only 12.6% of the applied P fertilizer taken up by plants [8].

In this context, biosolutions based on plant-growth promoting bacteria have been seen as potential sustainable tools [9, 10], able to support plant growth and yield while reducing and/or supressing of synthetic fertilizer use and, therefore, alleviating environmental degradation associated to their widespread use. The earliest commercial bacterial inoculants were primarily based on symbiotic bacteria of the genus *Rhizobium*, whose ability to establish nitrogen-fixing symbiosis with legumes crops has been exploited at a large scale since the early 20th century and remains one of the most established microbial inoculation strategies in agriculture [9]. More recently, research and commercial development have increasingly expanded toward non-symbiotic plant growth-promoting bacteria (PGPB), including free-living diazotrophic bacteria, as well as other beneficial bacteria enhancing phosphorus acquisition and plant growth. This diversification has driven to a surge in research interest [10–11] and to the expansion of the bacterial inoculant market [12].

In contrast to the nitrogen-fixing symbiotic bacterial inoculants, the agronomic performance of many non-symbiotic beneficial bacteria exhibits greater variability under field conditions, despite promising results observed under controlled or semi-controlled conditions [13–14]. While this variability is partially driven by pedoclimatic conditions, agricultural practices, and interactions with plant genotype and their microbiota, insufficient functional and ecological characterization of bacterial inoculants is likely a major contributing factor [15–16]. These beneficial strains are often commercialized based on a specific claim, although they might exhibit complementary traits that can also impact plant growth, but still remain largely unexplored. A deeper understanding of their mechanisms of action and ecological requirements is therefore essential to guide their field application and optimize their effectiveness.

A significant case study is *Methylobacterium symbioticum* strain SB0023/3, a facultative endophytic bacterium originally isolated from the spores of the arbuscular mycorrhizal fungus *Glomus iranicum* var. *tenuihypharum* [17]. *Methylobacterium* is a well-described bacterial genus whose members are prevalent in the phyllosphere of many plant species, and are well known for their facultative methylotrophy [18]. *M. symbioticum* SB0023/3 is actually commercialized by Corteva Agriscience under the commercial specialities Utrisha®N, BlueN® and Presto® N, registered for application on a broad range of crops including cereals, maize, oilseeds, horticultural and fruit crops [19]. Despite being primarily marketed for its ability to colonize internal plant compartments and fix atmospheric N_2_, providing a direct NH_4_^+^ supply to the host plant [19], the effectiveness of SB0023/3 strain on crop yield has proven to be inconsistent across several cropping systems. In cereal crops, contrasting responses have been reported in wheat and maize, both in field trails [20–23] and under controlled or semi-controlled conditions [21, 24]. Improved plants physiological responses, including increased SPAD values, delayed leaf senescence and improved photosynthetic parameters, have been observed in several studies [20, 22, 24]. However, these physiological responses did not consistently translate into significant increases in grain yield [20, 22] or dry matter yield [21].

Recent genomic analyses suggest that SB0023/3 strain may lack the essential genes encoding the structural components and the cofactor assembly machinery of the nitrogenase complex [25], suggesting that the observed improvements in physiological parameters may be mediated by other plant-beneficial traits than N_2_ fixation. Further investigations are therefore required to assess accurately the nitrogen-fixation potential of this strain, determinate whether SB0023/3 exhibits additional plant-growth-promoting traits, and characterize key physiological requirements relevant to its ecological competence.

This study aims to investigate the biofertilizing and biostimulating traits of *M. symbioticum* SB0023/3. To this end, we performed (i) an integrated characterization of the nitrogen fixation potential of SB0023/3, combining *in silico* analyses with *in vitro* and *in planta* measurements of nitrogenase activity; (ii) *in silico* SB0023/3 genomic functional analyses to identify putative plant-beneficial traits; (iii) measurement of enzymatic activities involved in phosphorus and nitrogen mobilisation; (iv) characterization of key physiological requirements relevant to the ecological competence of SB0023/ strain, through profiling its carbon and nitrogen assimilation and assessing its temperature-dependant growth kinetics.

## Materials and methods

### 1. Bacterial cultures

*Methylobacterium symbioticum* SB0023/3 was obtained as a pure strain from Agrene (Dijon, France), which supplied the strain under agreement with Corteva Agriscience (Guyancourt, France). The reference strain *M. oryzae* CBMB20 was obtained from the DSMZ (German Collection of Microorganisms and Cell Cultures). Both strains were maintained on 10% Tryptic Soy Agar at 28°C. For all experiments, a single colony of each strain was inoculated into 50 mL of Ammonium Mineral Salts (AMS) liquid medium with 0.5% methanol (Table 1 in S1 Data), and grown for approximately 60 h (28°C, 180 RPM) until reaching the mid-to-late exponential phase (5.2 × 10^8^ CFU mL^−1^; OD_600_ = 1).

**Table 1.** General features of *M. symbioticum* SB0023/3 genome.

| **Features** | **Chromosome** | **pMSB0023-3_1** | **pMSB0023-3_2** | **pMSB0023-3_3** | **Genome** |
|---|---|---|---|---|---|
| Size (bp) | 5,963,115 | 123,595 | 57,877 | 57,339 | 6,201,926 |
| Depth | 1.00× | 2.36× | 1.05× | 2.67× | - |
| GC content (%) | 70.29 % | 66.56 % | 65.88 % | 69.66 % | 70.17 % |
| Contigs | 1 | 1 | 1 | 1 | 4 |
| Contig L50 | - | - | - | - | 1 |
| Contig N50 | - | - | - | - | 5,963,115 |
| Genes | 5,584 | 132 | 58 | 84 | 5,857 |
| Coding sequences (CDS) | 5,478 | 132 | 57 | 82 | 5,748 |
| Unannotated CDS | - | - | - | - | 49 |
| CDS with eggNOG seed orthologs | 4,992 | 96 | 49 | 45 | 5,182 |
| CDS assigned to COG categories | 4,427 | 79 | 43 | 26 | 4,575 |
| CDS assigned to KEGG path-ways | 2,060 | 13 | 6 | 4 | 2,083 |
| tRNAs | 59 | 0 | 1 | 2 | 62 |
| rRNAs | 15 | 0 | 0 | 0 | 15 |
| tmRNAs | 1 | 0 | 0 | 0 | 1 |
| ncRNA | 12 | 0 | 0 | 0 | 12 |
| ncRNA-region | 19 | 0 | 0 | 0 | 19 |

### 2. Whole genome sequencing and *de novo* assembly

Genomic DNA was extracted from a 72-h culture of *M. symbioticum* SB0023/3 with the QIAGEN Genomic-tip 20/G kit, then whole-genome sequencing was performed by GenoScreen (Lille, France) using both short-read (Illumina) and long-read (Oxford Nanopore) sequencing technologies. Illumina libraries were prepared using the Illumina DNA Prep kit following the optimized GenoScreen protocol, and sequenced in a 2 × 150 bp paired-end run. Oxford Nanopore Technologies (ONT) libraries were prepared using the Native Barcoding Genomic DNA kit (SQK-NBD114.24) and sequenced on a FLO-FLG-114 flowcell.

Quality assessment of Illumina raw reads (1,628,295 reads) was performed using FastQC (v0.11.9) [26]. Adapter trimming was carried out with Trim Galore (v0.6.6) [27] and low-quality bases were filtered with PRINSEQ-lite (v0.20.4) [28], resulting in 1,440,730 retained reads. ONT reads were processed with Porechop (v0.2.4) [29] for adapter and chimera removal, and filtered for length (>1000 bp) and quality (>Q10) using Filtlong (v0.2.1) [30] resulting in 56,016 retained reads. Hybrid *de novo* assembly was performed using the Unicycler pipeline (Galaxy Version 0.5.1+galaxy0) [31]. Briefly, Illumina reads were first assembled into a multisized DeBruijn graph using SPAdes (v3.14.0) [32], which was then resolved and bridged using ONT reads. Circular replicons were oriented to start at reference genes (e.g., dnaA or repA) using TBLASTN (v2.14.1). Assembly metrics were obtained using Quast (Galaxy Version 5.3.0+galaxy1) [33] and sequencing coverage was calculated using CoverM (Galaxy Version 0.7.0+galaxy0) [34]. The genome completeness and contamination were assessed using Checkm2 (Galaxy Version 1.1.0+galaxy0) [35] (Table 2 in S1 Data).

**Table 2.** BLASTP alignment results of predicted proteins from *M. symbioticum* SB0023/3 against *K. pneumoniae* NifH and *R. capsulatus* DPOR subunits.

| **SB0023/3** | **Protein accession** | **Gene** | **Query cover** | **Length** | **Identity** | **E-value** | **Bitscore** |
|---|---|---|---|---|---|---|---|
| JEP-NDE_02510 | NIFH_KLEPN | *nifH* | 75% | 230 | 41.30% | 1.65 × 10<sup>-50</sup> | 160 |
| JEP-NDE_02510 | lcl\|Z11165.1_prot_CAA77523.1_9 | *bchL* | 96% | 287 | 71.43% | 7.04 × 10<sup>-150</sup> | 414 |
| JEP-NDE_02520 | lcl\|Z11165.1_prot_CAA77525.1_11 | *bchB* | 100% | 572 | 58.39% | 0.0 | 643 |
| JEP-NDE_02525 | lcl\|Z11165.1_prot_CAA77526.1_12 | *bchN* | 96% | 406 | 63.55% | 1.70 × 10<sup>-178</sup> | 496 |

**Table 3.** Assessment of cell-associated enzymatic activities involved in phosphorus and nitrogen acquisition/plant growth promotion of SB0023/3 strain in comparison with plant-probiotic strain *M. oryzae* CBMB20.

| **Strain** | **Alkaline phospha-tase (nmol.mg<sup>-1</sup>.h<sup>-1</sup>)** | **Acid phosphatase (µmol.mg<sup>-1</sup>.h<sup>-1</sup>)** | **Protease (nmol.mg<sup>-1</sup>.h<sup>-1</sup>)** | **Aminopeptidase (nmol.mg<sup>-1</sup>.h<sup>-1</sup>)** | **ACC deaminase (nmol.mg<sup>-1</sup>.h<sup>-1</sup>)** |
|---|---|---|---|---|---|
| CBMB20 | 861.46 ± 27.18 | 27.02 ± 1.04 | - | 79.27 ± 9.71 | 24.6 ± 10.0 |
| SB0023/3 | 290.28 ± 16.20 | 9.49 ± 0.74 | - | 130.54 ± 6.97 | 36.1 ± 8.78 |

### 3. Genome annotation and functional analyses

The assembled genome was annotated using Bakta (Galaxy version, 1.9.4+galaxy1, Bakta database: V5.0_2023-02-20). Mobile genomic elements were annotated using Integron Finder (Galaxy Version 2.0.5+galaxy1) for integrons, ISEScan (Galaxy Version 1.7.3+galaxy0) for insertion sequence elements with incomplete IS elements excluded and ICEberg v3.0 for integrative and conjugative elements (Table S3 in S1 Data). Plasmid and virus sequences were identified using geNomad (Galaxy version 1.12.0+galaxy0) with the conservative filtering preset (Table 4 in S1 Data). The quality of the virus-derived sequence was assessed with CheckV (Galaxy Version 1.0.3+galaxy0) (Table 5 in S1 Data). Biosynthetic gene clusters (BGCs) were predicted using the antiSMASH server with default parameters (https://antismash.secondarymetabolites.org, Table 6 in S1 Data).

**Table 4.** Assessment of extracellular enzymatic activities involved in phosphorus and nitrogen acquisition of SB0023/3 strain in comparison with plant-probiotic strain *M. oryzae* CBMB20.

| **Strain** | **Alkaline phospha-tase (nmol.mg<sup>-1</sup>.h<sup>-1</sup>)** | **Acid phosphatase (µmol.mg<sup>-1</sup>.h<sup>-1</sup>)** | **Protease (nmol.mg<sup>-1</sup>.h<sup>-1</sup>)** | **Aminopeptidase (nmol.mg<sup>-1</sup>.h<sup>-1</sup>)** |
|---|---|---|---|---|
| CBMB20 | 252.25 ± 12.43 | 2.55 ± 0.42 | - | - |
| SB0023/3 | 338.05 ± 31.78 | 2.90 ± 0.05 | - | - |

**Table 5.** General features of the *Methylobacterium* genomes analysed in the study, detailing their contiguity (number of contigs), their length (base count), their number of genes (gene count) and their number of annotated PGP genes (unique genes).

| **Strains** | **Contigs No.** | **Bases count** | **Gene count** | **Unique PGP genes** |
|---|---|---|---|---|
| ORS 2060 | 8 | 8,839,022 | 3,176 | 1,637 |
| 22A | 6 | 7,557,960 | 2,931 | 1,563 |
| NBRC 15690 | 170 | 6,791,170 | 2,657 | 1,503 |
| NMS14P | 3 | 6,877,688 | 2,608 | 1,481 |
| P1-11 | 129 | 6,784,948 | 2,593 | 1,457 |
| CBMB27 | 4 | 6,316,624 | 2,413 | 1,418 |
| DSM 5686 | 26 | 5,971,667 | 2,337 | 1,414 |
| 2A | 76 | 6,395,352 | 2,423 | 1,414 |
| CBMB20 | 1 | 6,286,629 | 2,430 | 1,409 |
| SB0023/3 | 4 | 6,201,926 | 2,405 | 1,408 |
| DSM 13060 | 612 | 6,671,206 | 2,399 | 1,345 |
| NBRC 15689 | 114 | 5,070,401 | 1,918 | 1,264 |

The predicted coding sequences (CDS) were annotated using eggnog Mapper (Galaxy Version 2.1.13+galaxy0), against eggNOG database v 5.0.2. COG functional categories and KEGG Orthology assignments for each CDS were selected using a minimum query coverage of 70 %, a minimum of sequence identity of 40 % and an e-value cutoff of 10^−5^. KEGG Orthology identifiers were used to assess the completeness of KEGG modules related to central and other carbohydrate metabolism, using KEGGREST in R (mapping file *ko00002*). Modules specific to Archaea, fungi, plants and animals were excluded. Module completeness was estimated by comparing the KOs identified in SB0023/3 genome with the theoretical KO sets defined for each module. Functional annotation and module completeness results are provided in Tables 7 and 8 in S1 Data, respectively.

**Table 7.** Growth parameters of SB0023/3 strain on Biolog PM1 carbon sources grouped by biochemical class. Values represent means ± standard deviation of growth parameters estimated from non-parametric spline fitting. Substrates indicate the number of PM1 carbon sources included in each biochemical class. For each column, different letters indicate significant differences among biochemical classes (Kruskall-Wallis, followed pairwise Wilcoxon tests with Holm adjustment, p < 0.05). λ: lag phase duration (h); µmax: maximum growth rate (OD_600_ h^−^); maxOD: maximum optical density (OD_600_); AUC: area under the growth curve (OD_600_.h).

| **Biochemical class** | **Substrates** | **λ** | **µmax** | **maxOD** | **AUC** |
|---|---|---|---|---|---|
| Carbohydrates and polyols | 25 | 6.39 ± 4.16<sup>a</sup> | 0.052 ± 0.019<sup>a</sup> | 0.62 ± 0.42<sup>a</sup> | 17.94 ± 9.60<sup>cd</sup> |
| Phosphorylated carbohy-drates | 4 | 5.19 ± 2.28<sup>a</sup> | 0.055 ± 0.011<sup>a</sup> | 0.54 ± 0.17<sup>ab</sup> | 17.76 ± 4.92<sup>abcd</sup> |
| Amino acids and peptides | 13 | 9.75 ± 6.46<sup>a</sup> | 0.057 ± 0.028<sup>a</sup> | 0.90 ± 0.69<sup>ab</sup> | 21.09 ± 12.05<sup>abcd</sup> |
| Carboxylic acids | 30 | 7.82 ± 3.95<sup>a</sup> | 0.066 ± 0.043<sup>a</sup> | 0.98 ± 0.65<sup>a</sup> | 28.53 ± 18.81<sup>bc</sup> |
| Amines and amides | 6 | 4.04 ± 1.50<sup>a</sup> | 0.042 ± 0.004<sup>a</sup> | 0.35 ± 0.03<sup>b</sup> | 10.96 ± 1.08<sup>ad</sup> |
| Nucleosides and nucleotides | 3 | 2.32 ± 1.22<sup>a</sup> | 0.035 ± 0.004<sup>a</sup> | 0.32 ± 0.01<sup>ab</sup> | 9.98 ± 0.65<sup>ab</sup> |
| Esters and polymers | 5 | 6.37 ± 3.64<sup>a</sup> | 0.060 ± 0.035<sup>a</sup> | 0.67 ± 0.48<sup>ab</sup> | 20.47 ± 14.28<sup>abcd</sup> |

**Table 8.** Growth parameters of SB0023/3 strain on Biolog PM3 nitrogen sources grouped by biochemical class. Values represent means ± standard deviation of growth parameters estimated from non-parametric spline fitting. Substrates indicate the number of PM3 nitrogen sources included in each biochemical class. For each column, different letters indicate significant differences among biochemical classes (Kruskall-Wallis, followed pairwise Wilcoxon tests with Holm adjustment, p < 0.05). λ: lag phase duration (h); µmax: maximum specific growth rate (OD_600_ h^−^); maxOD: maximum optical density (OD_600_); AUC: area under the growth curve (OD_600_.h).

| **Biochemical class** | **Substrates** | **λ** | **µmax** | **maxOD** | **AUC** |
|---|---|---|---|---|---|
| L-amino acids and derivatives | 30 | 25.04 ± 10.13<sup>ab</sup> | 0.095 ± 0.063<sup>a</sup> | 1.44 ± 0.61<sup>a</sup> | 56.58 ± 30.92<sup>a</sup> |
| D-amino acids | 7 | 21.87 ± 7.99<sup>ab</sup> | 0.053 ± 0.033<sup>a</sup> | 1.40 ± 0.76<sup>a</sup> | 48.70 ± 31.96<sup>a</sup> |
| Dipeptides | 12 | 23.71 ± 7.39<sup>a</sup> | 0.081 ± 0.041<sup>a</sup> | 1.28 ± 0.51<sup>a</sup> | 50.03 ± 23.06<sup>a</sup> |
| Amino sugars | 6 | 26.95 ± 9.70<sup>ab</sup> | 0.049 ± 0.026<sup>a</sup> | 1.05 ± 0.86<sup>a</sup> | 37.54 ± 31.15<sup>a</sup> |
| Amines and amides | 16 | 18.72 ± 7.67<sup>ab</sup> | 0.062 ± 0.034<sup>a</sup> | 1.10 ± 0.62<sup>a</sup> | 46.51 ± 27.14<sup>a</sup> |
| Nucleosides | 17 | 28.35 ± 12.20<sup>ab</sup> | 0.058 ± 0.034<sup>a</sup> | 1.12 ± 0.73<sup>a</sup> | 43.25 ± 33.85<sup>a</sup> |
| Inorganic nitrogen | 4 | 11.01 ± 1.43<sup>b</sup> | 0.089 ± 0.024<sup>a</sup> | 1.57 ± 0.38<sup>a</sup> | 73.16 ± 21.13<sup>a</sup> |

Carbohydrate-Active enzymes (CAZymes) were annotated using dbCAN. CAZy classes were identified using HMMER searches against CAZy database (e-value < 10^−15^; domain coverage > 35%), HMMER searches against dbCAN-sub HMM database of CAZyme subfamilies (e-value < 10^−15^; domain coverage > 35%), and DIAMOND searches against CAZy database (e-value < 10^−102^). The three dbCAN modules were run from the command line under Ubuntu v 24.04. Only CAZyme hits supported by at least two dbCAN tools were selected and assigned to CAZy classes. CAZyme annotation and substrate prediction results are provided in Table 9 in S1 Data.

All functional assignments were performed using BLASTP implemented on the Galaxy platform (NCBI BLAST + BLASTP, Galaxy version 2.16.0+galaxy0), with a minimum of query coverage of 70 %, a minimum of sequence identity of 40 % and an e-value cutoff of 10^−5^, unless specified otherwise [36]. When multiples hits aligned with the same query sequence, the hit with the highest bit score was selected.

#### 3.1 Profiling for nitrogen fixation potential

To assess the N_2_-fixing potential of SB0023/3 strain, its genome was searched for *nif* genes encoding enzymes involved in nitrogen fixation using BLASTP against the complete nif cluster (GenBank accession X13303.1) from the model diazotroph *Klebsiella pneumoniae* [37] (Table 10 in S1 Data). To assess the putative functions of Nif-like homologs, the SB0023/3 genome was searched for genes encoding the light-independent protochlorophyllide reductase (or dark-operative protochlorophyllide reductase, DPOR) and chlorophyllide a reductase (COR), using BLASTP against the photosynthetic cluster (GenBank accession Z11165.1) from the model photosynthetic bacterium *Rhodobacter capsulatus* [38] (Table 11 in S1 Data).

#### 3.2 Prediction of metabolic pathways involved in methylotrophy

Methylotrophic pathways in SB0023/3 strain were investigated using a custom database of enzymes involved in the methylotrophic pathways of reference *Methylobacterium* species: *M. extorquens* AM1 (ASM2268v1 assembly, GenBank accession GCA_000022685.1), *M. extorquens* PA1 (ASM1884v1 assembly, GenBank accession GCA_000018845.1) and *M. aquaticum* 22A (ASM154801v1 assembly, GenBank accession: GCA_001548015.1) (Table 12 in S1 Data). Methylotrophic pathways were defined according to Alessa et al. [39]. Putative homologs of enzymes involved in methylotrophy were identified by BLASTP searches against the custom dataset. To assess the completeness of each methylotrophic pathway investigated, the proportion of reference enzymes for which a putative homolog was detected in the bacterial genome was calculated. BLASTP alignment results are provided in Table 13 in S1 Data.

#### 3.3 Prediction of metabolic pathways involved in P-, N- and S-cycling processes

Metabolic pathways involved in Phosphorus (P), Nitrogen (N) and Sulfur (S) cycling processes of SB0023/3 strain were investigated by BLASTP searches against the phosphorus cycling (PCycDB, v1.1), nitrogen cycling (NCycDB, 2019) and sulfur cycling (SCycDB, 2022) databases, using the id2genemap, id2gene.map.2019Jul and id2gene.2020Mar mapping files to link sequence IDs to gene families, respectively. For functional annotation via NCycDB, a sequence identity threshold of 50% was applied. BLASTP alignment results against the NCycDB database, PCycDB database and SCycDB database are provided in Tables 14, 15 and 16 in S1 Data, respectively.

#### 3.4 Prediction of peptidase proteins

To identify putative peptidases in SB0023/3 genome, predicted protein sequences were searched against the MEROPS peptidase database (pepunit.lib) [40], using BLASTP with a minimal alignment length of 150 amino acids, a minimum of sequence identity of 40 % and an e-value cutoff of 10^−5^. Hits assigned to MEROPS inhibitor families were excluded. BLASTP alignment results (MEROPS annotation, ID and catalytic class) are provided in Table 17 in S1 Data. Putative peptidases were analysed using SignalP 6.0 (https://services.healthtech.dtu.dk/services/SignalP-6.0/) to identify N-terminal signal peptide sequences, associated with protein export pathways [41].

#### 3.5 Prediction of plant-growth promoting traits: PGPg Finder analysis

Plant-growth promoting (PGP) traits in SB0023/3 genome were predicted using the command-line tool PGPg Finder (v1.1.0) [42]. The genome_wf workflow was used, combining gene prediction with Prodigal (v2.6.3) and protein similarity searches with DIAMOND against the Plant-associated Bacteria web resource database (PLaBAse, v.1.02, PGPT-db fasta), with a minimum of query coverage of 70 %, a minimum of sequence identity of 40 % and an e-value cutoff of 10^−5^. For comparative genomic analysis, 11 additional *Methylobacterium* strains with reported plant growth-promoting traits were selected from the literature. The selected strains were: *M. oryzae* CBMB20, *M. extorquens* DSM 13060, *M. organophilum* NBRC 15689, *M. radiotolerans* NBRC 15690, *M. aquaticum* 22A, *M. phyllospherae* CBMB27, *M. sp.* 2A, *M. nodulans* ORS2060, *M. fujisawaense* DSM 5686, *M. sp.* NMS14P and *M. sp.* P1-11. Their genome sequences were retrieved from the NCBI database. Genomic characteristics are provided in Table 18 in S1 Data.

#### 3.6 Prediction of metabolic pathways involved in phytohormone and B-vitamin biosynthesis

Phytohormone-related pathways, including gibberellin, indole-3-acetic acid and trans-zeatin biosynthesis, were selected from published bacterial pathways [43–46]. Reference protein sequences were retrieved from UniProtKB and NCBI databases (Table 19 in S1 Data), and BLASTP alignment results for phytohormone biosynthesis are provided in Table 20 in S1 Data. B-vitamin biosynthesis pathways, including thiamine (B1), riboflavin (B2), NAD/niacin precursor (B3), pantothenate (B5), pyridoxine (B6), biotin (B7), folate (B9) and cobalamin (B12), were also searched in SB0023/3 genome. The essential enzymes of each pathway were selected from published descriptions of bacterial B-group vitamins biosynthesis pathways [47–49], and reference protein sequences were retrieved from UniProtKB database (Table 21 in S1 Data). BLASTP alignment results for B-vitamin biosynthesis are provided in Table 22 in S1 Data.

### 4. Phylogenetic tree inference

Twenty-eight protein sequences repesenting the four major clusters of nitrogenase reductase (NifH) were selected from Swiss-Prot (Table 23 in S1 Data). Cluster I (FeMo nitrogenase) included NifH sequences from *Rhizobium meliloti*, *M. nodulans*, *M. sp.*, *Azospirillum brasilense*, *Bradyrhizobium diazoefficiens*, *K. pneumoniae*, *Azotobacter chroococcum* mdc1, and *A. vinelandii*. Cluster II (alternative FeV and FeFe nitrogenases) included VnfH sequences from *Rhodopseudomonas palustris*, *A. vinelandii*, and *A. chroococcum* mcd1, and AnfH sequences from *Methanosarcina acetivorans*, *R. capsulatus*, and *A. vinelandii*; while cluster III (NifH proteins from anaerobic bacteria and archaea) included representatives from *Clostridium pasteurianum*, *Megalodesulfovibrio gigas*, *Methanococcus maripaludis*, and *Methanothermococcus thermolithotrophicus*. Cluster IV, containing NifH paralogues that are not involved in nitrogen fixation [50], was represented by BchL protein sequences from Alphaproteobacteria (*R. capsulatus*, *Cereibacter sphaeroides*, *M. radiotolerans*, *M. populi*, *Bradyrhizobium* sp. ORS 278, *R. palustris*), Betaproteobacteria (*Rubrivivax gelatinosus*), green sulfur bacteria (*Chlorobium chlorochromatii*), and green non-sulfur bacteria (*Chloroflexus aurantiacus*, *Roseiflexus castenholzii*). The MinD protein from *Escherichia coli* K-12 was selected as an outgroup [51]. For phylogenetic tree inference, briefly, protein sequences were aligned using the MUSCLE algorithm [52] implemented in MEGA v12.1 [53], and the [LG + G + I] substitution model [54] was selected using the Find Best-Fit Protein Model tool. The phylogenetic tree was then inferred using the Maximum Likelihood (ML) method, using 1,000 bootstrap replicates to assess branch support.

### 5. Synteny diagram

The syntenic organization of the photosynthetic gene cluster was compared between *R. capsulatus* and *M. symbioticum* SB0023/3 using pyGenomeViz (v1.0.0) [55]. For this alignment, the genomic region containing genes associated with the photosynthetic cluster (positions 466,528 – 511,379) was extracted from the GBK file of SB0023/3 genome. BLASTP alignments were then performed between CDSs from the two loci. Only the hit with the highest bit score was retained for each CDS. Links were drawn between putative homologs on neighbouring clusters, and shaded based on sequence identity, using a 40–100% identity scale.

### 6. Acetylene Reduction Assays

#### 6.1 *In vitro* acetylene reduction assay on pure cultures

Nitrogenase activity of *M. symbioticum* SB0023/3 was first assessed in pure cultures using an acetylene reduction assay (ARA), described by Valette et al. [56]. Briefly, an overnight pre-culture was grown in 50 mL of Nutrient Broth (NB) at 28°C, 140 RPM. Bacterial cells were harvested by centrifugation, washed three times with NB, and transferred into 150 mL plasma flasks containing 50 mL of Glucose Nitrogen-Free Mineral Medium (GNFMM) supplemented with 1.8 g/L agar. This semi-solid medium provides favourable microaerobic conditions for nitrogen fixation, as previously described [56]. Three replicate flasks were prepared for each strain. After approximately 60 h of incubation at 28°C under nitrogen-free conditions, the plasma flasks were sealed, and ten percent of the flask air was withdrawn and replaced with an equivalent volume of acetylene. The ethylene production was monitored for 68 h at 28°C without agitation, with gas samples (400 µL) collected every 2 h and analysed by gas chromatography (Girdel 30 analyser, flame ionization detector). Ethylene production rates were then calculated by linear regression during the ethylene accumulation phase, corresponding to an exponential increase in nitrogenase activity identified graphically, and expressed as ppm C_2_H_4_ h^−1^ (Table 24 in S1 Data).

#### 6.2 *In planta* acetylene reduction assay

Maize (commercial variety P7326) and soybean seeds (commercial variety Angelica) were sown into 0.2L pots filled with a soil-sand mixture (66% soil - 33% sand, v/v). The agricultural soil was a clay loam with 4.5% organic matter, 0.3% total N, a C/N ratio of 13.8 and a pH of 6.5, collected from the agroforestry platform at the Bouzule experimental farm (ENSAIA R&D Center, Meurthe-et-Moselle, France; 48.73° N, 6.31° E). Plants were grown in a growth chamber under the following conditions: 16 h light at 22°C/8 h dark at 18°C, with a relative humidity of 70% and 300 µmol.m^−2^.s^−1^ light intensity.

Maize plants were inoculated with *M. symbioticum* SB0023/3 at the four-leaf stage, 7 days before the first ARA measurements, using either 1.1 × 10^5^ CFU plant^−1^ (recommended field application for BlueN®-Corteva Agriscience) or 10^8^ CFU plant^−1^. The SB0023/3 inoculum was prepared from a 60-h liquid culture grown in AMS medium. Briefly, bacterial cells were harvested by centrifugation, washed twice with sterile 0.85% NaCl solution, and resuspended in sterile 0.85% NaCl solution supplemented with 0.1% Tween 20 (v/v). The inoculum was applied by foliar spraying onto the emerging leaf of each plant using a disinfected hand-pump sprayer. Maize plants sprayed with sterile 0.85% NaCl solution supplemented with 0.1% Tween 20 (v/v) were used as negative controls, and soybean plants inoculated with *B. diazoefficiens* G49, using a commercial peat-based inoculum (Gaillard) according to the manufacturer’s recommendations, were used as positive controls. For soybean plants, the inoculum was applied to seeds before sowing, and plants were grown for 25 days before the first ARA measurements, until the formation of functional nodules. Six biological replicates were used for each treatment.

Nitrogen fixation was then assessed using the acetylene reduction assay described by Hardy et al. [57], with modifications. After sampling, plants were washed with distilled water and placed in a 0.565 L airtight glass flask. A volume of 25 mL of air was withdrawn from each flask and replaced with 25 mL of acetylene, corresponding to approximately 4.4% (v/v). In addition, 1 mL of krypton was injected as an internal control to assess the flask airtightness. Its concentration was monitored during the 48 h of incubation. At each sampling time (0, 18, 24, 42, and 48 h), the headspace of the flasks was homogenized before a 10 mL sample was withdrawn and transferred into a pre-evacuated 10 mL crimped vial (internal pressure: 4 × 10^−^² mbar). Gas samples were analysed by gas chromatography (GC Trace 1310 analyser, flame ionization detector). Ethylene concentrations were determined from peak areas using an external calibration curve, and ethylene production rates (nmol.h^−^¹) were calculated by linear regression of ethylene accumulation over time (Table 25 in S1 Data).

### 7. *In vitro* enzymatic potential of SB0023/3 strain

#### 7.1 Biochemical characterization using API assays

Enzymatic activities of *M. symbioticum* SB0023/3 were screened using API 20 NE and API ZYM strips (bioMérieux, France). Bacterial cultures were adjusted to 1.5 × 10^8^ CFU.mL^−1^ and 1.5 × 10^9^ CFU.mL^−1^ before inoculation of the API 20 NE and API ZYM strips, respectively. API 20 NE strips were incubated at 28°C for 7 days. Nitrate reduction, indole production and glucose fermentation tests were assessed after 24 h of incubation. The remaining reactions were assessed 7 days after incubation, according to the manufacturer’s instructions. API ZYM strips were incubated at 37°C for 4 hours and reactions were evaluated immediately after incubation, according to the manufacturer’s instructions. Results are provided in Table 26 in S1 Data.

#### 7.2 Phosphatase and aminopeptidase activities

*M. symbioticum* SB0023/3 and *M. oryzae* CBMB20 were cultured for approximately 5.5 days in phosphorus-deficient AMS medium (Table 1 in S1 Data) to induce phosphatase activity (E.C. 3.1.3.2), or in peptone-supplemented AMS medium (Table 1 in S1 Data) to induce leucine aminopeptidase (E.C. 3.4.11.1) activity. After centrifugation (4200 RPM, 10 minutes, 4°C), the supernatants were collected and filtered through 0.2-microm filters, to assess extracellular activities, whereas bacterial pellets were washed twice with 0.1 M Tris-HCl buffer (pH 7.6) and resuspended in sterile ultrapure water, to assess cell-associated activities. Suspensions were adjusted to a bacterial concentration of 5.2 × 10^8^ CFU.mL^−1^ and permeabilized with toluene (1%, v/v).

The fluorogenic substrates 4-methylumbelliferyl-phosphate (MUF-P) and L-Leucine-7-amido-4-methylcoumarin (Leu-AMC) were used to quantify phosphatase and aminopeptidase activities, respectively. Sodium acetate buffer (0.5 M, pH 5.5) was used for acid phosphatase (ACP) activities, whereas Tris-HCl buffer (0.1 M, pH 8.0) was used for alkaline phosphatase (AP) and leucine aminopeptidase (LEU) activities. One hundred µL of the bacterial suspension (10^6^ CFU final concentration) and 100 µL of the corresponding substrate solution (200 µM final concentration) were added to each well of a black 96-well microplate. Microplates were incubated for 1 h (AP) or 2 h (ACP and LEU) at 37°C. Fluorescence was measured at an excitation wavelength of 360 nm and an emission wavelength of 460 nm using a microplate reader (Synergy HT, Bio Tek Instruments). Protein content was quantified according to Bradford [58]. Enzymatic activities were normalized to total protein content and expressed as µmol of MUF or AMC released mg^−^¹ protein h^−^¹. Individual measurements are provided in Table 27 in S1 Data.

#### 7.3 Protease activity

Protease activity was assessed using gelatine and casein (2%, w/v) as substrates, according to Ladd and Butler [59], with the following modifications. *M. symbioticum* SB0023/3 and *M. oryzae* CBMB20 were cultured for approximately 5.5 days in gelatine-supplemented AMS medium (Table 1 in S1 Data) to induce proteolytic activity. Supernatants and bacterial suspensions were prepared as described above, and bacterial suspensions were adjusted to 8 × 10^6^ CFU.mL^−1^. Six hundred µL of a bacterial suspension (4.8 × 10^6^ CFU final concentration) and 600 µL of 2% gelatine or 2% casein substrate solution prepared in 0.1M Tris-HCl buffer (pH 8.0) were mixed and incubated at 45°C for 4 h. The reaction was stopped by adding 400 µL of 10% trichloroacetic acid (TCA). The mixture was centrifuged at 10,000 RPM for 2 minutes. Five hundred microlitres of the supernatant were then mixed with 750 µL of 1.4 M sodium carbonate solution and 250 µL of diluted Folin-Ciocalteu reagent (16.5%, v/v). After 5 minutes of incubation at room temperature, absorbance was measured at 680 nm. Protein content was quantified according to Bradford [58], and protease activity was expressed as µg of tyrosine released.mg^−1^ protein.h^−1^. Individual measurements are provided in Table 27 in S1 Data.

#### 7.4 ACC deaminase activity

*M. symbioticum* SB0023/3 and *M. oryzae* CBMB20 were cultured for approximately 5.5 days in AMS medium supplemented with 3 mM 1-aminocyclopropane-1-carboxylic acid (ACC) as the sole nitrogen source (Table 1 in S1 Data). Crude extracts were prepared and assayed as described by Penrose and Glick [60], and ACC deaminase activity was determined from the amount of α-ketobutyrate produced by measuring the absorbance at 540 nm. Protein content was quantified according to Bradford [58]. Activities were normalized to total protein content and expressed as µmol of α-ketobutyrate produced.mg^−1^ protein.h^−1^. Individual measurements are provided in Table 27 in S1 Data.

### 8. Determination of carbon and nitrogen assimilation profiles

PM1 and PM3 phenotypic microarray plates (Biolog, USA) were used to determine the carbon and nitrogen assimilation profiles of SB0023/3, respectively. Fresh colonies of SB0023/3 grown for 7 days were resuspended in 2 mL of IF-0 solution to reach an OD_590_ of 1. An aliquot of 1 mL was then diluted in 9.9 mL IF-0 solution supplemented with a tetrazolium dye, reaching a final OD_590_ of 0.1. The resulting suspension was used to inoculate PM1 microplates according to the manufacturer’s instructions. For PM3 microplates, 110 µL of 2 M sodium succinate/200 µM ferric citrate were added to the suspension prior to inoculation. Three independent PM1 and PM3 plate replicates were performed. All Biolog microplates were incubated at 28°C under continuous orbital shaking in a microplate reader (Synergy HT, Bio Tek Instruments). The absorbance at 590 nm was measured every 15 minutes, over 48 h for PM1 microplates and over 72 h for PM3 microplates. Raw data of BIOLOG PM1 and PM3 phenotypic microarrays are provided in Tables 28 and 29 in S2 Data, respectively.

### 9. Data processing and statistical analyses

Unless otherwise specified, experiments were performed with three biological replicates. Results are expressed as mean ± standard deviation. Statistical analyses were performed in R (version 4.5.2). Data were analysed by one-way ANOVA followed by Tukey post-hoc tests. Before ANOVA, normality and homogeneity of variances were assessed using Shapiro-Wilk and Bartlett tests, respectively, at a 95% confidence level. Data that did not meet ANOVA assumptions were transformed or analysed using the non-parametric Kruskal-Wallis test followed by pairwise Wilcoxon post-hoc tests.

For BIOLOG assays, raw OD_590_ values measured with the microplate reader were converted to equivalent 1-cm cuvette OD_600_ values using the linear transformation: y = 2.8756 x − 0.0199. For each well, the absorbance values were corrected by subtracting the initial reading (T0) from all subsequent time points [62]. Growth curves were fitted using a non-parametric smoothing spline approach implemented with the smooth.spline function in R, and growth parameters including maximum growth rate (µmax), maximum optical density (ODmax), the length of the lag phase (λ) and the area under the growth curve (AUC) were determined from the fitted growth curves, as described by Vaas et al. [63]. To discriminate metabolic responses of SB0023/3 strain from backgound signal, a substrate was considered metabolized by SB0023/3 strain when its maximum baseline-corrected ODmax over the three replicated exceeded 0.3 over the 48h-incubation (PM1) or 72h-incubation (PM3) period, as in previous BIOLOG studies [64–65]. Substrates were grouped by biochemical family (Table 30 in S2 Data).

## Results

### 1. Genome information

The genome of *Methylobacterium symbioticum* SB0023/3 genome was previously sequenced using Illumina technology. The previous assembly consisted of 247 contigs and had poor assembly metrics [17]. We resequenced the SB0023/3 genome, using a hybrid Illumina–Oxford Nanopore approach. The new assembly consisted of one single 5,963,115-bp chromosome, two putative plasmids pMSB0023-3_1 and pMSB0023-3_2 of 123,595 bp and 57,877 bp, respectively (Table 1), and one 57,339-bp viral sequence pMSB0023-3_3, affiliated with *Caudoviricetes* (Table 4 in S1 Data). The assembly had a L50 of 1, an N50 of 5,963,115, an estimated completes of 100.0% and an estimated contamination of 0.28% (Table 1; Table 2 in S1 Data). The assembly was submitted to NCBI GenBank (BioProject PRJNA1538169; BioSample SAMN63814499).

Both putative plasmids had high geNomad plasmid scores and each contained a plasmid hallmark gene (Table 4 in S1 Data). No conjugation genes were detected on either plasmid (Table 4 in S1 Data). geNomad classified the fourth contig pMSB0023-3_3 as a putative viral sequence with a virus score of 0.93. The lack of terminal repeat sequences and proviral coordinates suggested that the viral sequence was not classified as an integrated provirus (Table 4 in S1 Data). CheckV also classified pMSB0023-3_3 as a high-quality viral contig, with 99.8% estimated completeness and no detectable contamination (Table 5 in S1 Data). Our assembly was similar to the published ASM5357068v1 assembly [66], as our chromosomal sequence was only 1,226 bp shorter than reported by the authors. The same authors reported two forms of the pMSB0023-3_3 viral contig, either integrated into the chromosome or excised and circularized as an episome, consistent with the observations in our study.

Bakta identified 5,748 coding sequences across all contigs. The coding density of SB0023/3 genome was 85.2% (Table 1). Functional annotation using eggNOG-mapper assigned 5,182 CDS to eggNOG seed orthologs, among which 4,575 CDS were assigned to COG functional categories and 2,083 CDS were mapped to KEGG pathways. The most represented COG functional categories were amino acid transport and metabolism (11.28%), followed by inorganic ion transport and metabolism (10.85%), excluding unknown functions (11.28%) or unassigned CDSs (6.61%; S1 Fig). Other major categories included signal transduction mechanism (10.22%), cell wall/membrane/envelope biogenesis (10.18%) and cell motility (7.95%; S1 Fig). The most represented KEGG categories included carbohydrate metabolism, amino acid metabolism and energy metabolism, signal transduction and membrane transport (S2 Fig).

We identified 21 insertion sequences (IS) in SB0023/3 genome. These sequences accounted for 6.65% and 6.74% of pMSB0023-3_1 and pMSB0023-3_2, respectively, and 0.25% of the chromosome. IS256 and IS110 were the most frequent IS families (six and four copies, respectively; Table 3 in S1 Data). No integron-related elements were detected, whereas one integrative and mobilizable element was predicted on pMSB0023-3_1 (Table 3 in S1 Data). antiSMASH identified six putative biosynthetic gene clusters (BGCs): NI-siderophore-, terpene-, redox-cofactor-, NAPAA-, hybrid hserlactone/terpene- and T1PKS/terpene-associated clusters (Table 6 in S1 Data). No biosynthetic clusters were detected on plasmid or viral sequences.

### 2. Biofertilizing potential of SB0023/3 strain

#### Assessment of nitrogen fixation

Nif protein homologs were searched for in SB0023/3 genome using BLASTP analysis against the complete nif cluster of the model diazotroph *Klebsiella pneumoniae*. Only JEPNDE_02510 met the predefined thresholds and was detected as a putative NifH homolog (Table 2). A second predicted protein, JEPNDE_02400, also showed similarity to NifH, although it fell below the identity threshold with a sequence identity of 36.3% (Table 6 in S1 Data). Some metalloproteins evolutionarily related to nitrogenase, such as proteins involved in photosynthetic pigment biosynthesis, may be identified as putative NifH homologs by sequence homology analyses. We also searched for homologs of proteins encoded by the photosynthetic gene cluster of the model bacterium *Rhodobacter capsulatus*. The SB0023/3 genome contained putative homologs of all three DPOR subunits (BchL, BchB and BchN) (Table 2). In particular, the JEPNDE_02510 sequence showed a stronger match to BchL than to the nitrogenase reductase NifH, with higher sequence identity (71.4% vs. 41.3%), query coverage (96% vs. 75%) and bitscore (414 vs. 160; Table 2).

The study of the genomic context of the putative homologs of BchL, BchB and BchN subunits, JEPNDE_02510, JEPNDE_02520 and JEPNDE_02525, revealed that genes encoding those homologs formed a gene cluster with the same organization as the bchLBN gene cluster (Fig 1A). This genomic organization supports the annotation of JEPNDE_02510 as a BchL subunit of the light-independent protochlorophyllide reductase. Similarly, the second NifH putative homolog JEPNDE_02400, was located within a conserved *bchXYZ* locus encoding for chlorophyllide a reductase, adjacent to JEPNDE_02395 (*bchY*) and JEPNDE_02390 (*bchZ*). This gene order appears consistent with its annotation as a BchX subunit of the chlorophyllide a reductase complex.

**Fig 1.**
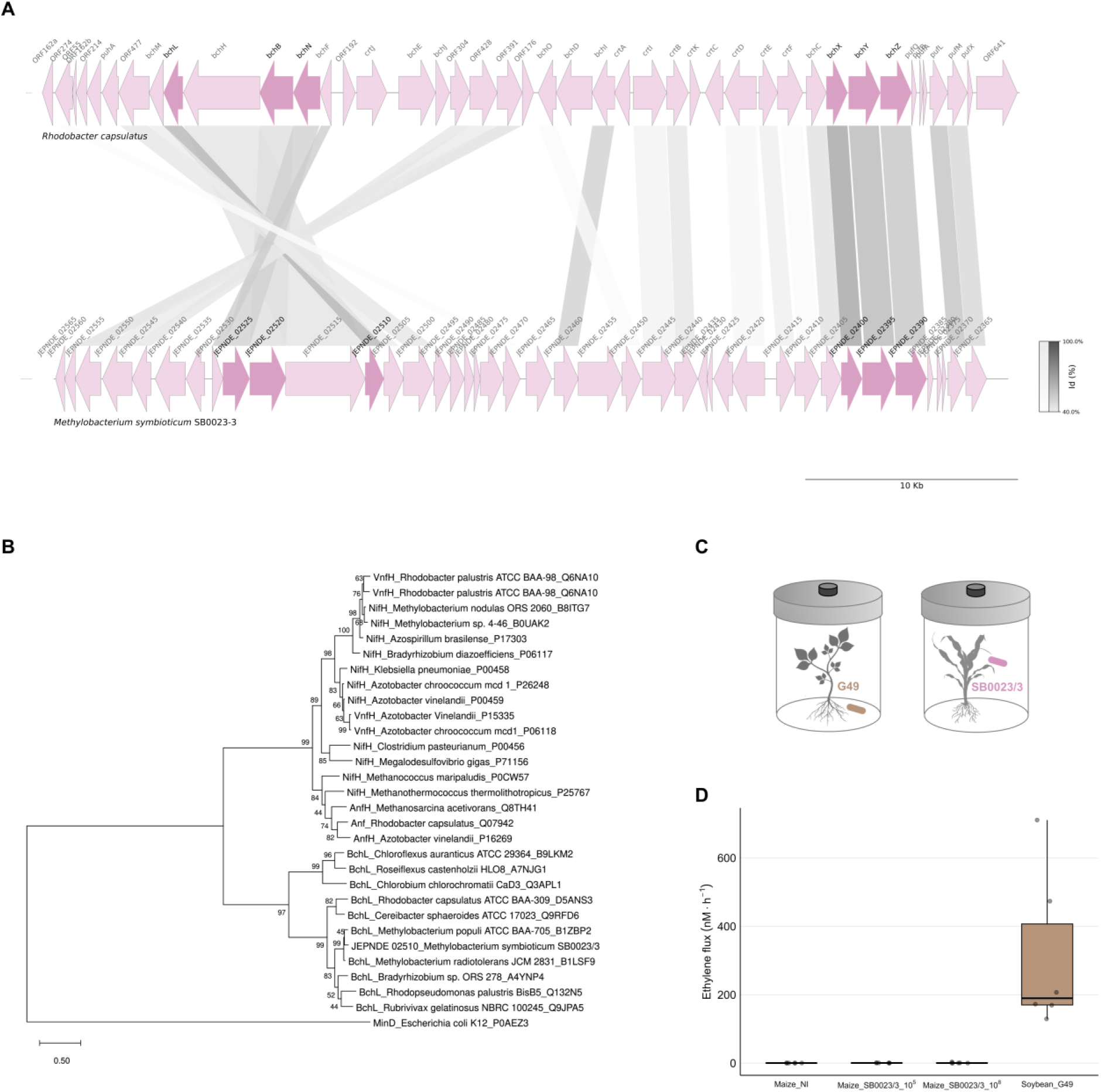
Assessment of nitrogen fixation potential of *M. symbioticum* SB0023/3. (**A**) Synteny comparison of the photosynthesis gene cluster between *R. capsulatus* and SB0023/3. Arrows represent predicted coding sequences and indicate gene orientation. Grey polygons connect homologous CDSs identified by BLASTP, with shading proportional to amino acid identity. The SB0023/3 locus is shown in reverse orientation for visualization purposes. Scale bar: 10 kb. (**B**) Phylogenetic tree integrating the NifH-homologous JEPNDE_02510 protein sequence of SB0023/3 within dinitrogenase reductases (NifH, VnfH, AnfH) and L-subunit of Dark-Operative Protochlorophyllide Reductase (BchL) clusters. The phylogenetic tree was constructed using the Maximum Likelihood method and Le-Gascuel (2008) LG model, with 1000 bootstraps, using MEGA (v12.1). The number for each node is bootstrap percentages, and the tree is rooted using *E. coli* K12 MinD protein as an outgroup. (**C**) Experimental setup used to assess nitrogen fixation by ARA, with plants placed in hermetically sealed 0.565L flasks for ethylene production rate measurements. (**D**) Ethylene production rate (nmol h^−^¹) measured under each experimental condition (n = 6) over 48 h. Maize_NI: non-inoculated maize (negative control); Maize_SB0023/3_10^5^: maize inoculated with SB0023/3 strain (1.1 × 10^5^ CFU applied per plant); Maize_SB0023/3_10^8^: maize inoculated with SB0023/3 strain (10^8^ CFU applied per plant); Soybean_G49: soybean with functional nodules inoculated with G49 strain (positive control).

Sequence similarity analysis alone may not be sufficient to establish protein function of JEPNDE_02510. A maximum likelihood phylogenetic tree based on amino acid sequences was constructed (Fig 1B). As expected, the phylogenetic tree separated NifH and BchL sequences into distinct clades. The JEPNDE_02510 protein sequence from *M. symbioticum* SB0023/3 clustered with BchL sequences from *Methylobacterium* spp. (Fig 1B). This result further supported its annotation as the BchL subunit of the DPOR complex. Genomic analyses provided no evidence of a functional nitrogenase complex in SB0023/3.

Culture-based and acetylene reduction assays provided no evidence of nitrogen fixation by SB0023/3. First, SB0023/3 strain was unable to grow on nitrogen-free media such as modified AMS medium without a nitrogen source, or on the novel nitrogen-free medium described by Allner et al. [66], except for rare and poorly pigmented colonies, lacking the characteristic pink pigmentation associated with *Methylobacterium* spp. Nitrogenase activity was then assessed by ARA after incubation in semi-solid nitrogen-free medium. SB0023/3 showed ethylene production rates close to zero during the exponential phase of nitrogenase activity, whereas the positive control, *A. vinelandii* DSM 2289, exhibited measurable acetylene reduction. No significant ethylene production was detected in maize seedlings seven days after inoculation with SB0023/3 regardless of the inoculation dose. Soybean plants inoculated with *Bradyrhizobium diazoefficiens* G49 exhibited significant ethylene production (mean 310.54 ± SEM 94.74 nmoles C_2_H_4_h^−1^ plant^−1^; Fig 1D).

#### Nitrogen acquisition and metabolism

A total of 30 nitrogen-cycling genes were identified by BLASTP search against NCycDB in SB0023/3 genome, corresponding to 21 unique genes (Fig 2A). We identified four genes associated with assimilatory nitrate reduction: *narB*, *nasA, nasB* and *nirA* (Fig 2B). This pathway reduced nitrate (NO_3_^−^) to ammonium (NH_4_^+^) in the cytoplasm of the bacterial cell. The two main pathways for ammonium assimilation in most prokaryotes were identified in SB0023/3 genome: the glutamine synthetase – glutamate synthase pathway (GS/GOGAT), encoded by *glnA* (GS) and *gs_K00265/6* subunits (GOGAT), and the glutamate dehydrogenase (GDH), encoded by *gdh* (Fig 2B) [67]. The *amt* gene, which encodes for an ammonia permease (Fig 2B) involved in ammonium transport across the cell membrane, was also detected [68]. The urease structural gene cluster was detected to be incomplete, as only *ureB* and *ureC* genes were detected (Fig 2B).

**Fig 2.**
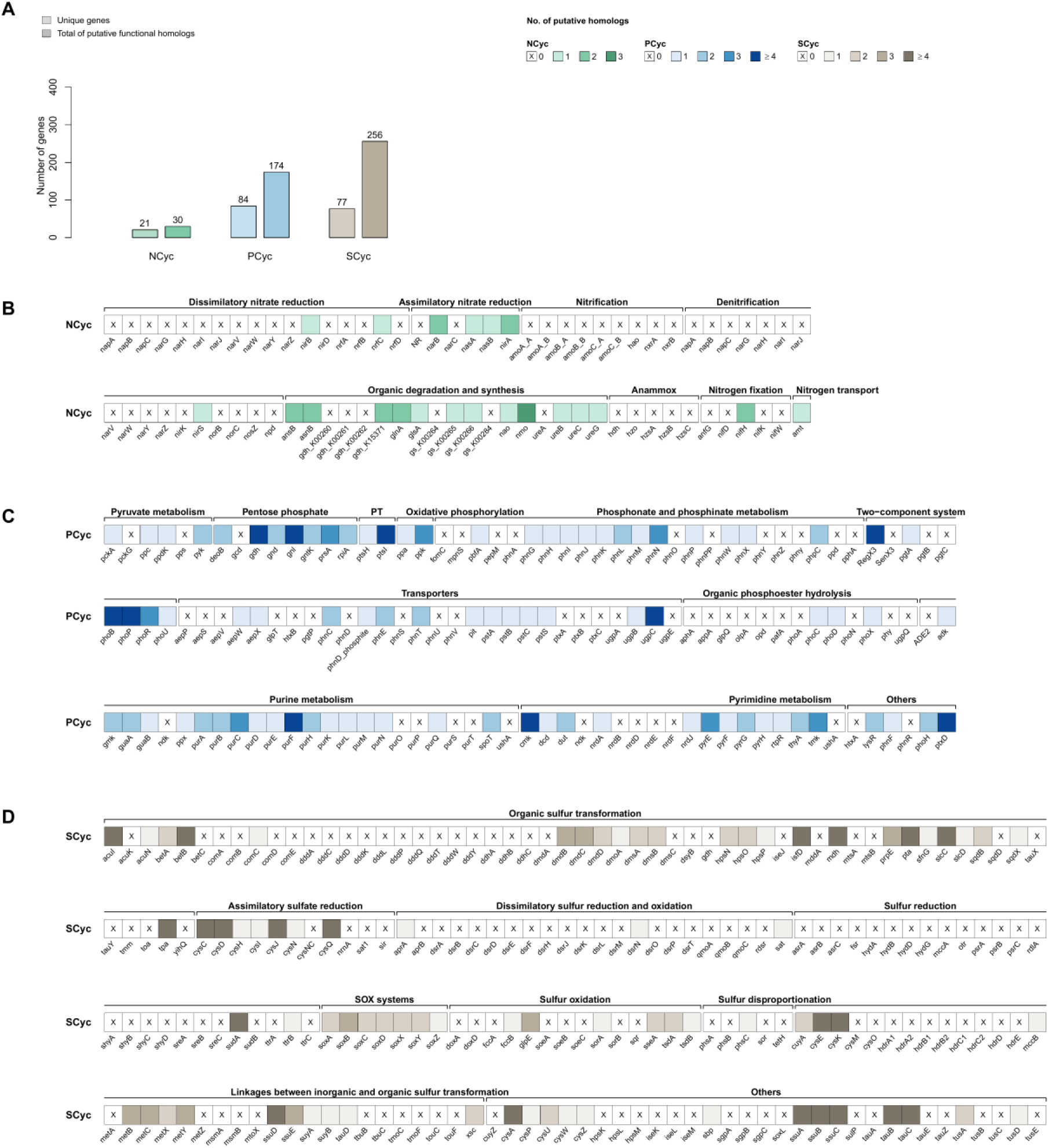
Detection of putative homologs involved in phosphorus (P), nitrogen (N) and sulfur (S) cycling in SB0023/3 genome. (**A**) Total number of P-, N- and S-cycling genes detected in SB0023/3 genome. (**B**) Heatmap presenting homologs of N-cycling genes, covering 8 N-cycling processes. Green squares represent putative homologs detected by BLASTP analysis (e-value ≤ 10^−5^; coverage ≥ 70%; sequence identity ≥ 50%) against NCyc database, with colour intensity reflecting the number of gene copies. (**C**) Heatmap presenting homologs of P-cycling genes, covering 10 P-cycling processes. PT, Phosphotransferase system. Blue squares represent putative homologs detected by BLASTP analysis (e-value ≤ 10^−5^; coverage ≥ 70%; sequence identity ≥ 40%) against PCyc database, with colour intensity reflecting the number of gene copies. (**D**) Heatmap presenting homologs of S-cycling genes, covering 8 S-cycling processes. Brown squares represent putative homologs detected by BLASTP analysis (e-value ≤ 10^−5^; coverage ≥ 70%; sequence identity ≥ 40%) against SCyc database, with colour intensity reflecting the number of gene copies.

To assess SB0023/3 potential for organic N compounds utilization, predicted proteins were screened against the MEROPS database. The MEROPS search identified 51 putative peptidase-related proteins, mainly assigned to serine and metallopeptidase families (Table 9 in S1 Data). SignalP predicted N-terminal signal peptides in 11 of these proteins. Protease and aminopeptidase activities were assessed using qualitative and quantitative assays. API 20 NE tests indicated positive urease and gelatinase activities, whereas nitrate reduction, nitrite reduction and arginine dihydrolase activities were not detected (Table 26 in S1 Data). API ZYM assays detected leucine arylamidase and trypsin-like activities, while valine arylamidase, cystine arylamidase and α-chymotrypsin activities were not detected (Table 26 in S1 Data). Cell-associated L-leucine aminopeptidase activity was approximately 1.6-fold higher in SB0023/3 than in the reference strain *M. oryzae* CBMB20 (df = 4, p = 0.002). No protease activity was detected in either fraction, and no extracellular aminopeptidase activity was detected (Tables 3 and 4).

#### Phosphorus acquisition and metabolism

We identified 174 phosphorus-cycling genes in SB0023/3 genome, corresponding to 84 unique genes (Fig 2A). In addition to genes of central metabolism (pyrimidine, purine and pyruvate metabolism, pentose phosphate pathway), the genome contained *phoR* and *phoB*, which encode the PhoR-PhoB two-component system involved in inorganic phosphate sensing (Fig 2C). Three distinct transport systems were detected: a phosphonate transport system encoded by the *phnC*, *phnD*, *phnE* and *phnF*; a high-affinity Pi transport system encoded by *pstS*, *pstC*, *pstA* and *pstB*; and a low-affinity Pi transport system, encoded by *pit* (Fig 2C).

Three genes related to polyphosphate (poly-P) metabolism were detected: *ppk* encoding the polyphosphate kinase (PPK), *ppx*, encoding the exopolyphosphatase (PPX), and *ppa*, encoding an inorganic pyrophosphatase (PPA) (Fig 2C). PPX hydrolyses polyphosphate polymers, whereas PPA hydrolyses inorganic pyrophosphate, suggesting potential for poly-P turnover. Several genes encoding extracellular enzymes involved in organic phosphate mineralization were detected as well: *phoD* and *phoX*, encode alkaline phosphatases, whereas *phoC* encodes an acid phosphatase (Fig 2C). The SB0023/3 genome contained a nearly complete phn operon, including the *phnGHIJKLM* genes of the C-P lyase complex (e.g., the conversion of phosphonates to phosphate). We also detected *phnW*, *pbfA* and *phnX* (Fig 2C), which participate in the degradation of 2-aminoethylphosphonate (AEP), the most common naturally occurring phosphonate [69]. No homologs of glycerophosphodiester phosphodiesterases and phytases, commonly associated with phosphorus mineralization, were detected.

API ZYM tests indicated alkaline phosphatase, acid phosphatase and naphthol-AS-BI-phosphohydrolase activities in SB0023/3 (Table 26 in S1 Data). Both alkaline and acid phosphatase activities were detected in the cell-associated and extracellular fractions (Tables 3 and 4). In the cell-associated fraction, alkaline and acid phosphatase activities were significantly lower in SB0023/3 than in the reference strain *M. oryzae* CBMB20, (df = 4, p = 2.87 × 10^−5^ and p = 1.87 × 10^−5^, respectively). In contrast, extracellular alkaline phosphatase activity was significantly higher in SB0023/3 than in CBMB20 (df = 4, p = 0.013), whereas extracellular acid phosphatase activity did not differ significantly between the two strains (df = 4, p = 0.234).

#### Sulfur metabolism

BLASTP search against SCycDB identified 256 sulfur-cycling genes, corresponding to 77 unique genes (Fig 2A). We primarily examined pathways for reduced sulfur compound oxidation and organic sulfur compound degradation. Indeed, these pathways may contribute to sulfate formation.

The genome contained the complete *soxXYZABCD* cluster for thiosulfate oxidation to sulfate (Fig 2D). Some sox systems are also involved in the oxidation of other reduced sulfur compounds (sulfite, elemental sulfur or sulfide) [70]. The *tsdA* and *tsdB* genes for the thiosulfate oxidation were also detected (Fig 2D). The genome contained also several genes for organosulfonate degradation. The *hpsO*, *hpsP*, and *hpsN* genes for DHPS conversion to sulfolactate, were detected (Fig 2D), together with *suyA* and *suyB*, encoding the sulfolactate sulfo-lyase SuyAB responsible for C-S bond cleavage and sulfite release [71]. The detection of *slcC* and *slcD* and *cuyA* suggested an alternative sulfolactate degradation pathway [71]. The *ssuD*, *ssuE*, and *tauD* genes for alkanesulfonate and taurine desulfonation were also detected (Fig 2D). Both pathways release sulfite, which can then be oxidized to sulfate [72]. Sulfur transport genes included the sulfonate transporter *ssuABC*, the sulfate/thiosulfate ABC transporter encoded by *cysA*, *cysU*, *cysW* and *cysP*, and the high-affinity sulfate transporter CysZ (Fig 2D).

### 3. Biostimulant potential of SB0023/3 strain

#### Comparative analysis of predicted plant growth-promoting traits

A PLaBAse analysis was performed to compare the predicted plant growth-promoting traits of SB0023/3 strain with those of 11 previously characterized *Methylobacterium* strains. SB0023/3 had an intermediate number of unique PGP genes compared with the reference dataset (Table 5), and hierarchical clustering grouped SB0023/3 with *M. oryzae* CBMB20, *M. phyllosphaerae* CBMB27, *M. fujisawaense* DSM 5686 and *M.* sp. 2A (Fig 3). SB0023/3 strain had above-average gene counts in several plant interaction and stress response categories, including adaptation to the plant immune system (Z-Score = 2.35), nitrogen acquisition (Z-Score = 1.39), abscisic acid degradation (Z-Score = 1.24), plant signal-ubiquinone production (Z-Score = 1.05), heavy metal detoxification (Z-Score = 1.02) and cytokinin derivative production (Z-Score = 0.92) (Fig 3). In contrast, categories related to plant colonization and surface attachment were less represented than in the reference genomes.

**Fig 3.**
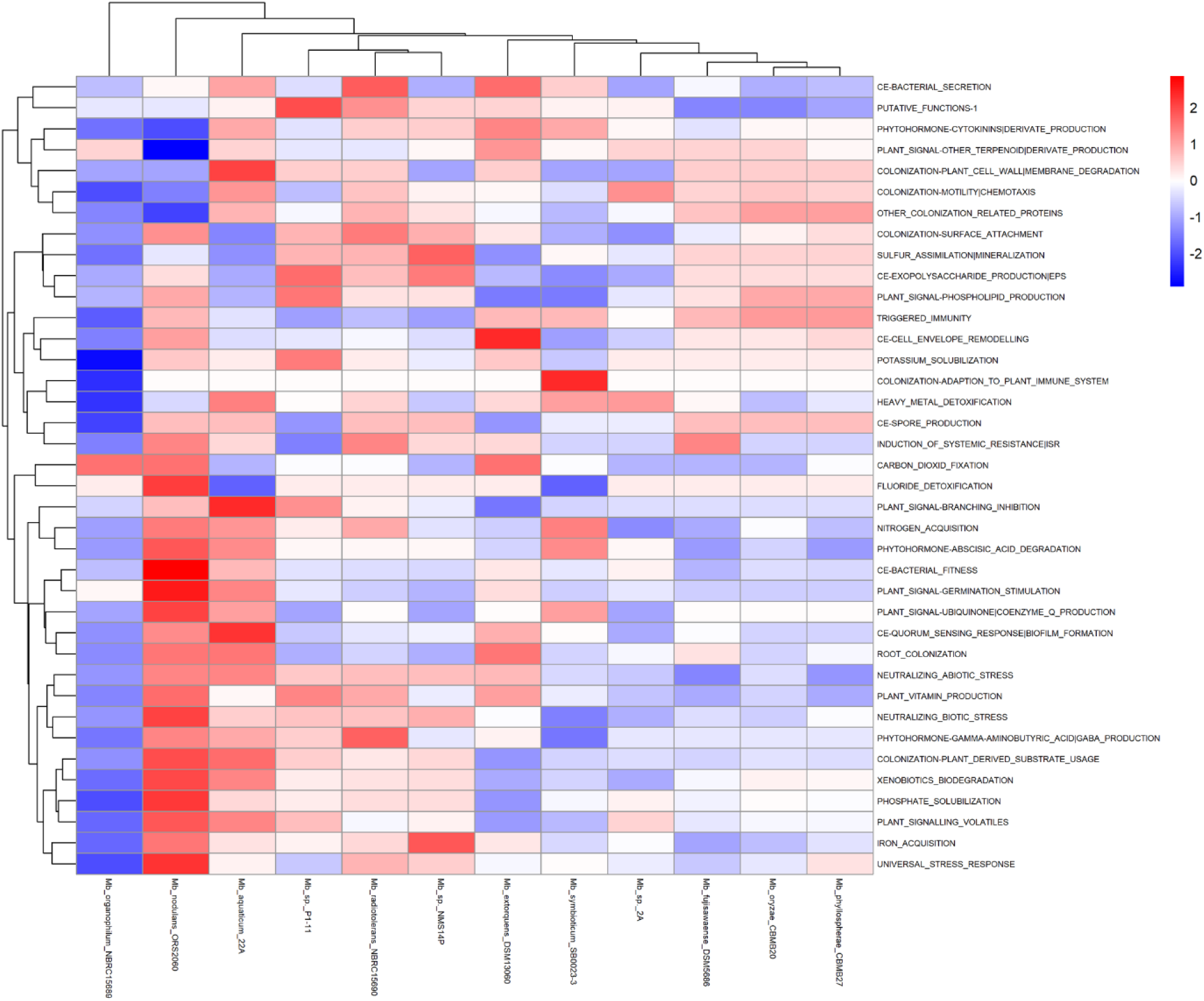
Comparative heatmap of plant growth-promoting traits detected in *Methylobacterium* genomes. The heatmap depicts the relative abundance of plant growth-promoting genes identified using PGPg_finder based on the PLaBAse PGPT ontology. Gene counts were aggregated by Level-3 (Lv3) functional categories and compared between SB0023/3 strain and 11 *Methylobacterium* strains reported as plant growth-promoting bacteria. Values represent Z-score normalized gene counts. Red indicates higher relative abundance and blue lower relative abundance of each PGP trait. Columns are hierarchically clustered to highlight similarities among genomes.

#### Phytohormone-related genes and ACC deaminase activity

We searched the SB0023/3 genome for genes involved in phytohormone biosynthesis. Only one of the five core enzymes required for gibberellin biosynthesis in rhizobia, SDRGA, was detected in SB0023/3 genome (Fig 4A). Regarding indole-3-acetic acid (IAA), only one of the three core enzymes involved in the indole-3-acetonitrile (IAN) pathway was detected (Fig 4A). Although the complete L-tryptophan biosynthesis operon was detected (Fig 4A), none of the investigated IAA biosynthesis pathways was complete. Two enzymes of the tRNA-dependent cytokinin biosynthesis pathway, the tRNA-isopentenyltransferase MiaA and the methylthiotransferase MiaB, were detected in SB0023/3 genome, together with cytokinin riboside 5’-monophosphate phosphoribohydrolase YvdD (Fig 4A). The *acdS* gene, encoding ACC deaminase involved in the regulation of ethylene levels, was also identified in SB0023/3 genome (Fig 4A). ACC deaminase activity was detected and quantified *in vitro*, with no significant difference between SB0023/3 and *M. oryzae* CBMB20 (Table 3).

**Fig 4.**
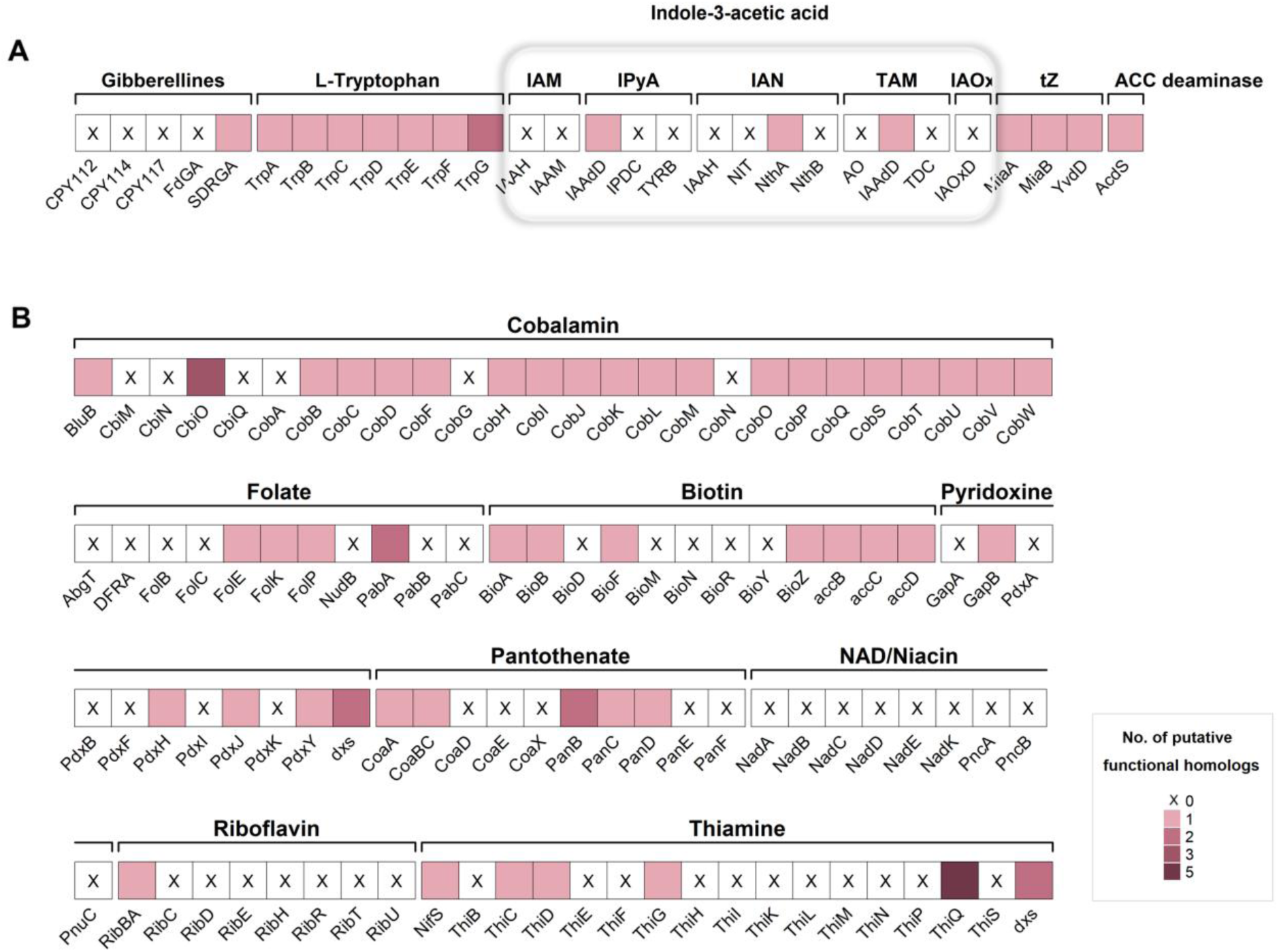
SB0023/3 genome mining for genes involved in plant growth-promoting factors biosynthesis. (**A**) Heatmap presenting homologs of key enzymes indole-3-acetic acid (IAA) biosynthesis, trans-Zeatin (tZ) biosynthesis, and ACC deaminase activity identified in SB0023/3 genome. IAA biosynthesis pathway include IAM, indole-3-acetamide pathway; IPyA, Indole-3-pyruvate pathway; IAN, Indole-3-acetonitrile pathway; TAM, Tryptamine pathway and IAOx, Indole-3-acetaldoxime pathway. Pink squares indicate putative homologs detected by BLASTP analysis (e-value ≤ 10^−5^; coverage ≥ 70%; sequence identity ≥ 40%), with colour intensity reflecting the number of gene copies. (**B**) Heatmap presenting homologs involved in B-vitamin biosynthesis in SB0023/3 genome, including cobalamin (B12), riboflavin (B2), thiamine (B1), NAD/niacin precursor (B3), biotin (B7), folate (B9), pantothenate (B5), pyridoxine (B6). Pink squares indicate putative homologs detected by BLASTP analysis (e-value ≤ 10^−5^; coverage ≥ 70%; sequence identity ≥ 40%), with colour intensity reflecting the number of gene copies.

#### Predicted B-vitamins biosynthesis pathways

B-vitamins are essential in plant homeostasis [73]. Therefore, we searched the SB0023/3 genome for genes involved in B-vitamin biosynthesis. Most *de novo* B-vitamin biosynthetic pathways were predicted to be incomplete, including those for cobalamin, folate, biotin, pantothenate, riboflavin, NAD/niacin and thiamine (Fig 4B). Only the pyridoxine salvage pathway was predicted to be complete, with both essential enzymes required for synthesis of PLP were detected in SB0023/3 genome, coded by *pdxH* and *pdxY* (Fig 4B).

### 4. Carbon and nitrogen metabolism: relevance to plant-associated niches

#### Predicted carbon utilization pathways

KEGG module analysis was used to assess the genomic potential of SB0023/3 for carbohydrate and organic carbon metabolism (Fig 5A). Several central carbon metabolism modules were incomplete, including the Entner-Doudoroff pathway, the citrate cycle, the pentose phosphate pathway, gluconeogenesis and pyruvate oxidation. Only two modules were predicted to be complete, PRPP biosynthesis and the ethylmalonyl pathway. In contrast, modules associated with plant cell wall-derived carbohydrate degradation were mostly incomplete or absent. No complete modules were detected for degradation of complex polysaccharides such as pectin, or monomers such as D-galacturonate degradation and D-glucuronate. Modules related to inositol phosphate/phytate and sulfoquinovose degradation were also absent or poorly represented.

**Fig 5.**
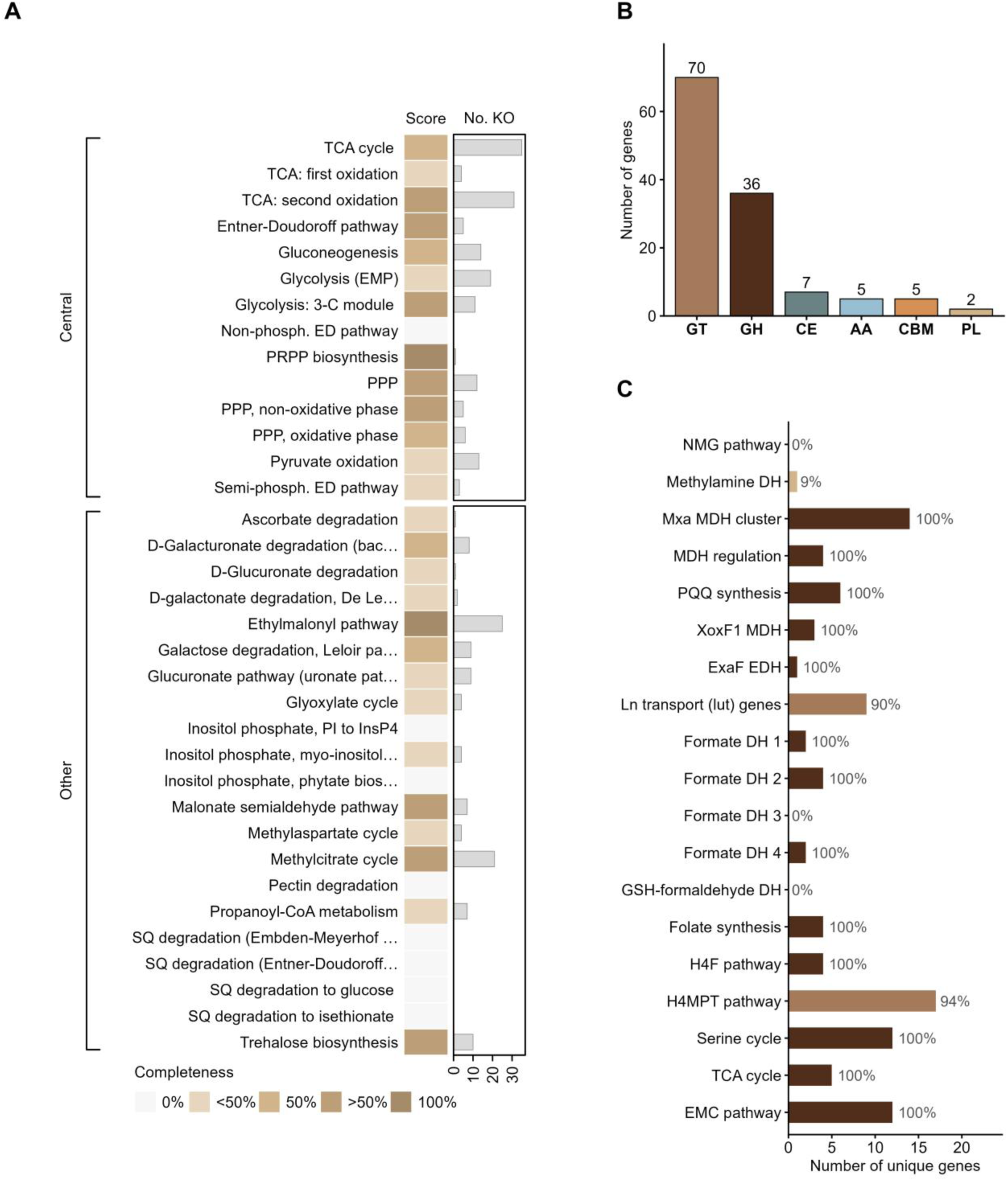
Genomic potential for carbon utilization of SB0023/3 strain. (**A**) Completeness of KEGG pathways associated with carbohydrate metabolism. Pathway completeness is represented by colour intensity: 0, absent pathway; 1, < 50% complete; 2, 50% complete; 3, > 50% complete; 4, complete pathway. (**B**) Distribution of CAZyme-encoding genes in SB0023/3 genome. (**C**) Completeness of methylotrophy-related metabolic pathways in SB0023/3, inferred from BLASTP (e-value ≤ 1e-05; coverage ≥ 70%; sequence identity ≥ 40%) detection of homologs within referenced gene clusters from *Methylobacterium extorquens* AM1 and PA1, and *Methylobacterium aquaticum* 22A strains. Those clusters were used as reference (i.e., 100%) for completeness evaluation.

A total of 125 carbohydrate-active enzymes were identified in SB0023/3 genome, distributed among the six CAZy classes. Glycosyltransferases (GTs) and glycoside hydrolases (GHs) were the most abundant classes, with 70 and 36 predicted enzymes, respectively (Fig 5B). The SB0023/3 genome contained several complete methylotrophy gene clusters (Fig 5C). Most modules involved in methanol oxidation and downstream C1 metabolism were complete or nearly complete, including the Ca²^+^-dependent Mxa methanol dehydrogenase system, the PQQ biosynthesis cluster, the lanthanide-dependent XoxF methanol dehydrogenase cluster, formate dehydrogenases, H4F/H4MPT-linked C1 pathways, the serine cycle and the ethylmalonyl-CoA pathway (Fig 5C). Most genes of the lanthanide transport and utilization cluster were also detected. Modules associated with methylamine utilization were poorly incomplete or absent, including the N-methylglutamate pathway and methylamine dehydrogenase (Fig 5C).

#### Carbon and nitrogen utilization profiles

The carbon and nitrogen assimilation profiles of SB0023/3 were assessed using baseline-corrected growth kinetics from Biolog PM1 and PM3 microplates. A metabolic response was detected for 86 of the 95 tested carbon sources (Fig 6) and 92 of the 95 tested nitrogen sources (Fig 7). Among carbon sources, lag phase duration (λ) and maximum growth rate (µmax) did not differ significantly between substrate classes, whereas substrate class significantly affected overall metabolic response (estimated by AUC) and biomass yield (estimated by maxOD). Conversely, among nitrogen sources, substrate class significantly affected lag phase duration and maximum growth rate.

**Fig 6.**
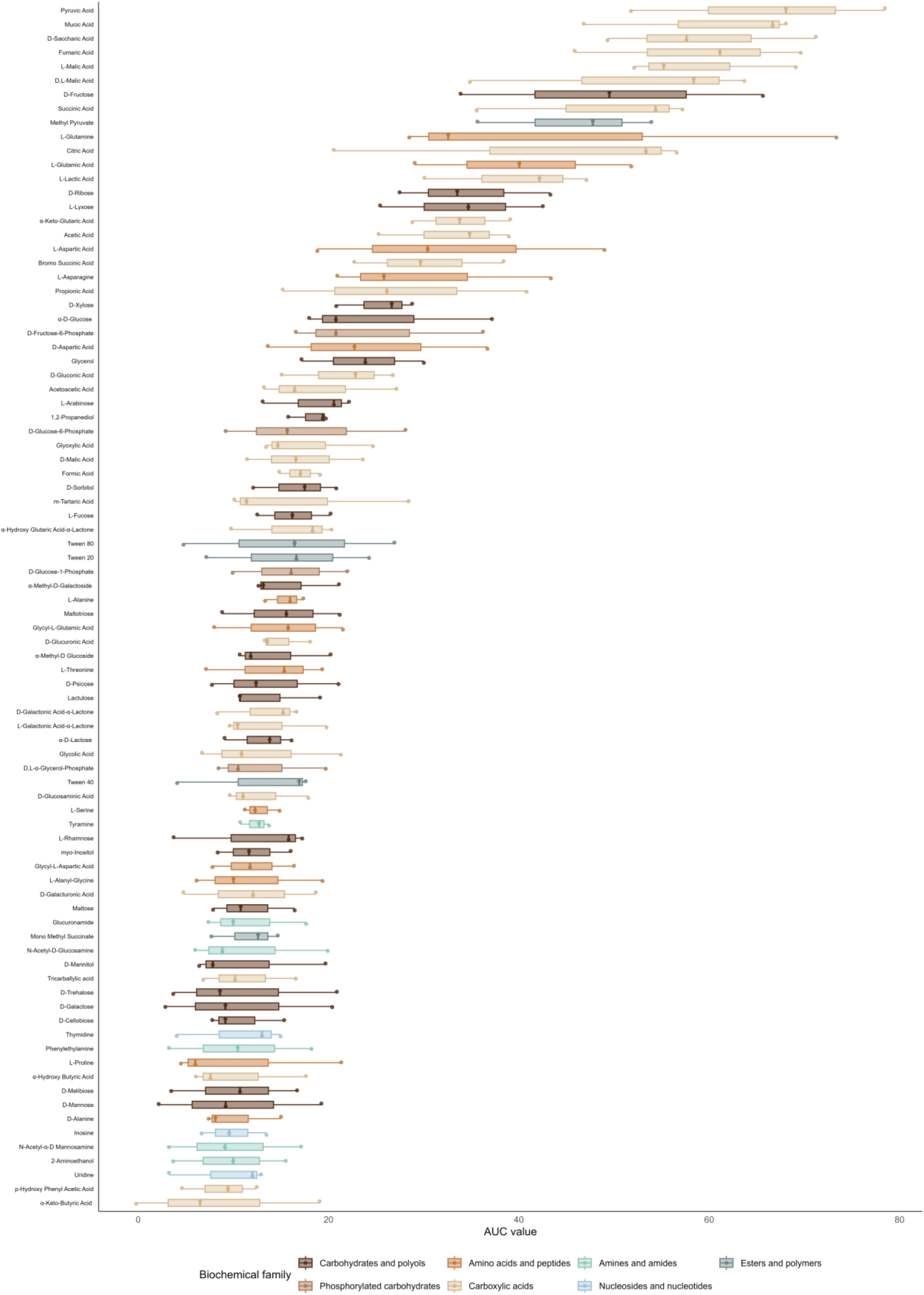
Carbon assimilation profile of SB0023/3 strain. Carbon source utilization by SB0023/3 strain determined using BIOLOG PM1 plate. Results are represented as interquartile ranges of AUC values obtained from model-free splines analysis. The bar within each box represents the mean of three replicates, and its color indicates substrate type.

**Fig 7.**
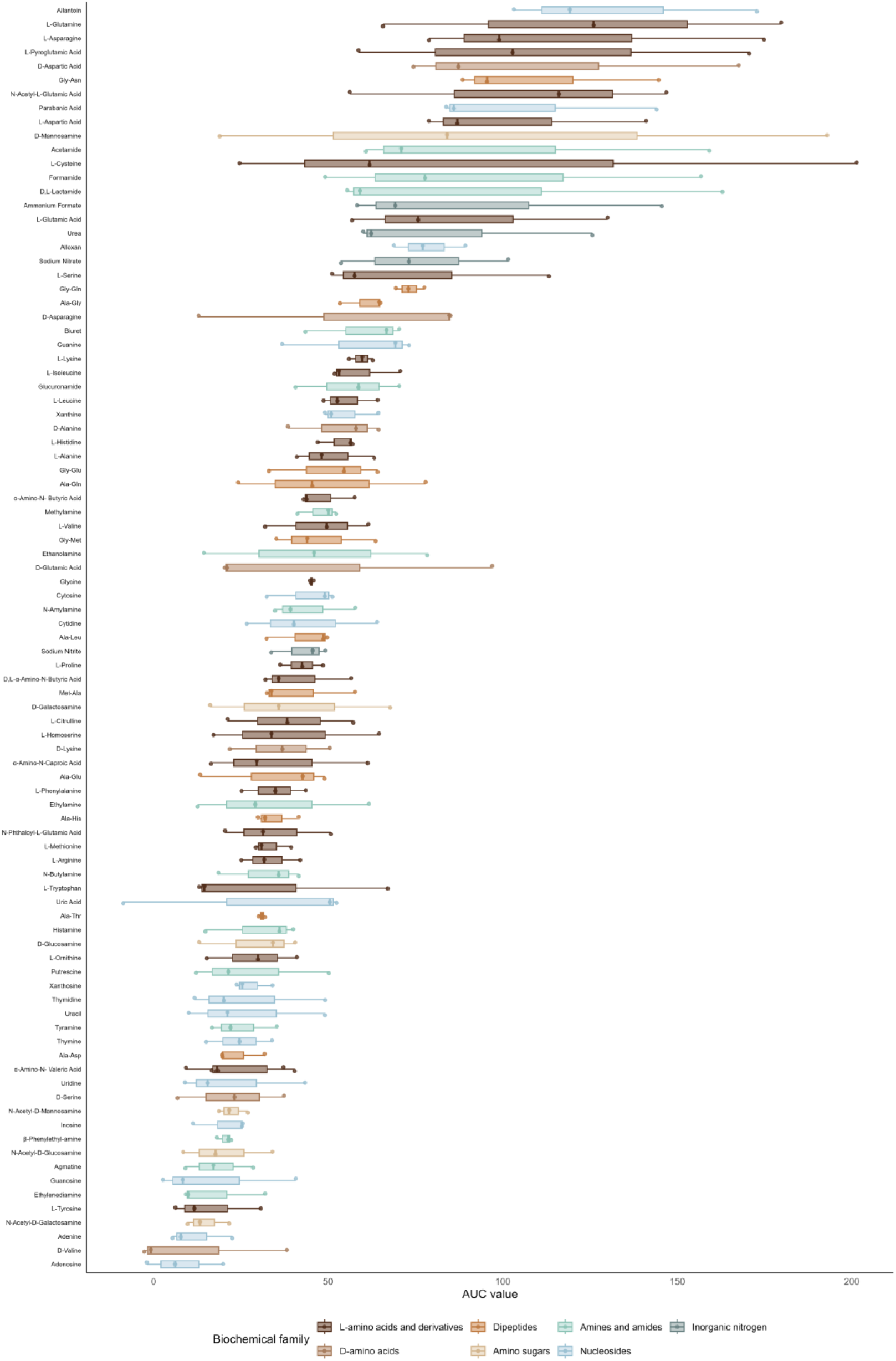
Nitrogen assimilation profile of SB0023/3 strain. Nitrogen source utilization by SB0023/3 strain determined using BIOLOG PM3 plate. Results are represented as interquartile ranges of AUC values obtained from model-free splines analysis. The bar within each box represents the mean of three replicates, and its color indicates substrate type.

For carbon sources, overall metabolic responses differed significantly among substrate classes (Kruskal–Wallis test, χ² = 19.79, df = 6, p = 0.003). The highest AUC values were observed for carboxylic acids, followed by carbohydrates and polyols, whereas amines/amides and nucleosides/nucleotides showed the lowest metabolic responses (Table 7). Post-hoc Wilcoxon tests with Holm adjustment revealed significantly higher AUC values for carboxylic acids compared with amines/amides (p < 0.001), and for carbohydrates/polyols compared with nucleosides/nucleotides (p = 0.049). Biomass yield also differed significantly among carbon substrate classes (Kruskal–Wallis test, χ² = 19.81, df = 6, p = 0.003), with significantly higher values for carboxylic acids and carbohydrates/polyols than for amines/amides (Post-hoc pairwise Wilcoxon with Holm adjustment, p = 0.027 and p = 0.043, respectively).

For nitrogen sources, lag phase duration (Kruskal–Wallis test, χ² = 15.67, df = 6, p = 0.016) and maximum cell respiration rate (Kruskal–Wallis test, χ² = 14.46, df = 6, p = 0.025) differed significantly among biochemical classes (Table 8). Post-hoc Wilcoxon tests with Holm adjustment revealed a significantly shorter lag phase for inorganic nitrogen sources, compared with dipeptides (Post-hoc pairwise Wilcoxon with Holm adjustment, p = 0.046), whereas no significant pairwise differences were detected for maximum growth rate (Table 8).

## Discussion

### Functional basis of the biofertilizing and biostimulant potential of SB0023/3 strain

The nitrogen fixation potential of *M. symbioticum* SB0023/3, currently commercialized as a free-living diazotroph, has been a subject of debates. Notably, Giller et al. [25] investigated the presence of genes encoding NifHDKENB in SB0023/3 genome assembly available at that time (CECT 9862 assembly, GenBank accession GCA_902141845.1) [17]. In this fragmented genome assembly, comprising 247 contigs, Giller et al. [25] reported two NifH-like homologues, putatively assigned to light-independent protochlorophyllide reductase subunit L (BchL) and chlorophyll a reductase subunit X (BchX). However, assembly fragmentation can introduce biases into comparative analyses, by producing truncated ORFs at contig boundaries, therefore complicating CDS prediction and increasing the risk of misannotation, due to the reduced informational content of truncated sequences [74]. In contrast, our updated genome assembly of SB0023/3 strain displayed high contiguity and identified 81 additional predicted CDS compared with the CECT 9862 assembly. The improved genome assembly and expanded gene repertoire therefore prompted a reassessment of the nitrogen-fixation ability of SB0023/3 strain.

Our updated genomic analyses confirmed that SB0023/3 genome lacked the complete *nif* gene cluster encoding the canonical nitrogenase complex, in accordance with the findings of Giller et al. [25]. Synteny and phylogenetic analyses conducted in our study further supported the reassignment of these putative NifH-homologs as BchL and BchX. In previous studies, the ability of SB0023/3 to fix N_2_ has been suggested by its ability to grow on nitrogen free-media [17, 66]. However, our growth assays on two different nitrogen-free culture media resulted only in rare and barely visible colonies lacking the characteristic pink pigmentation associated with *Methylobacterium* spp. These observations suggested that SB0023/3 strain persists rather than actively grows on nitrogen-free media, which may reflect its inability to fix N_2_. Consistently, no detectable nitrogenase activity was observed in acetylene reduction assays performed either on pure cultures of SB0023/3 under nitrogen-free conditions, or on plants inoculated with SB0023/3.

Since *M. symbioticum* SB0023/3 has now been demonstrated to be a non-diazotrophic strain, its reported effects on plant physiology in diverse agricultural settings [20, 22, 24] would likely be mediated by alternative plant-growth promoting traits. Therefore, we investigated the biofertilizing potential of SB0023/3 strain, focusing on traits involved in nitrogen, phosphorus and sulfur mobilization. SB0023/3 displayed limited potential for the decomposition and mineralization of organic N compounds, and consequently for the release of mineral N forms available for plant uptake. Leucine arylamidase activity was detected in SB0023/3 strain, consistent with arylamidase activities reported in several *Methylobacterium* species using API ZYM profiles [39], which is interesting as arylamidase activity in soils have been proposed as indicators of nitrogen mineralization [75]. In the present study, we showed that SB0023/3 strain displayed cell-associated L-leucine aminopeptidase activity, whereas no detectable activity was observed in the cell-free extracellular fraction. The cell-associated activity was approximately 1.6-fold higher than that measured in *M. oryzae* CBMB20, a plant-probiotic strain previously characterized for plant growth-promoting properties [76]. To our knowledge, this is the first time that aminopeptidase activities are reported for this genus. Considering proteolytic activities, quantitative assays failed to detect caseinolytic or gelatinolytic activity in either SB0023/3 or CBMB20. It should be mentioned that only one report described the production of an extracellular alkaline protease by a pink-pigmented facultative methylotrophic strain affiliated with *Methylobacterium*, strain MSF46 [77]. Overall, these results suggest that SB0023/3 can hydrolyze peptide-derived substrates, facilitating the utilization of organic N compounds available in plant-associated environments. It may also be relevant to the original habitat of SB0023/3, associated with AMF spores, which have been reported to contain N-rich storage compounds [78]. Although no extracellular aminopeptidase activity was detected in cell-free culture supernatants, cell-associated enzymes may potentially be released through bacterial turnover or cell lysis. Therefore, a contribution of SB0023/3 aminopeptidase activity to organic N processing *in planta* cannot be excluded, but its relevance to plant N nutrition remains to be demonstrated. Urease activity appears to be common among

*Methylobacterium* species, enabling them to hydrolyze urea into ammonia [39]. Some authors have proposed that this activity may contribute to nitrogen cycling in plant-associated environments [79]. Interestingly, the qualitative urease activity detected in SB0023/3 was consistent with the strong metabolic response to urea observed in the Biolog assay, despite genomic analysis suggesting an incomplete canonical urease structural gene cluster. This apparent discrepancy between genomic prediction and phenotypic observations warrants further investigation.

Genomic and enzymatic analyses suggested that SB0023/3 harbors a potential for phosphorus mobilization. The detection of genes involved in polyphosphate metabolism suggests a capacity for intracellular phosphate storage and remobilization under fluctuating phosphate availability [80]. In addition, the detection of alkaline phosphatases, including PhoD and PhoX, and an acid phosphatase, PhoC, supports a potential for organic phosphorus mineralization. This genomic potential was consistent with the detection of both cell-associated and extracellular acid and alkaline phosphatase activities in our *in vitro* assays. Compared with *M. oryzae* CBMB20, SB0023/3 exhibited a lower cell-associated acid and alkaline phosphatase activities, whereas it displayed higher extracellular alkaline phosphatase activity. This suggests that SB0023/3 strain could contribute to hydrolysis of organic phosphorus compounds, releasing inorganic phosphate in the plant-associated environment. Phosphatase activities have already been described in *Methylobacterium* species [79]. Interestingly, SB0023/3 encoded the core components required for C-P lyase activity, as previously reported in some *Methylobacterium* genomes [75, 81], together with a complete 2-aminoethylphosphonate degradation pathway and an associated phosphonate transport system. The presence of phosphonate-utilization genes suggests that SB0023/3 is adapted to exploit phosphonate-derived P in plant-associated niches, as reported for other plant-associated or endophytic bacteria including *Rhizobium* Leaf68, *Pantoea agglomerans* CPHN2, *Saccharibacillus brassicae* ATSA2T and *Paenibacillus* spp. [82–85].

Genomic analyses of SB0023/3 strain also suggest a potential contribution to sulfur-cycling in plant-associated environments, supported by the presence of genes involved in reduced sulfur oxidation and organosulfonate utilization. The detection of a complete sox system indicates a potential for thiosulfate oxidation to sulfate, the main inorganic form of sulfur assimilated by plants. Regarding organosulfonate utilization, SB0023/3 strain harbors potential to metabolize DHPS, a sulfoquinovose-derived organosulfonate, as well as two pathways for sulfolactate degradation. This potential is ecologically relevant, as sulfoquinovose is derived from sulfoquinovosyldiacylglycerol, an abundant sulfolipid of photosynthetic membranes, and its bacterial degradation generates organosulfonate intermediates such as DHPS and sulfolactate [86]. With the sulfonate transporter and sulfate/thiosulfate transport systems detected, these genomic features suggest SB0023/3 ability for sulfur acquisition and adaptation to inorganic and organic sulfur sources scavenging in plant-associated niches. Their direct relevance for plant sulfur nutrition remains to be demonstrated.

The comparative PLaBAse analysis indicates that *M. symbioticum* SB0023/3 does not represent an outlier among *Methylobacterium* strains previously characterized *in vitro* for plant-growth promoting potential, either in terms of number of predicted PGP-genes or overall functional profile. The highest number of unique PGP-related genes was observed in *M. nodulans* ORS 2060, a well-characterized nitrogen-fixing *Methylobacterium* strain, whereas SB0023/3 displayed an intermediate PGP gene content. Hierarchical clustering grouped SB0023/3 with *Methylobacterium* strains displaying comparable intermediate PGP profiles, including *M. oryzae* CBMB20, *M. phyllospherae* CBMB27, *M. fujisawaense* DSM 5686 and *M*. sp. 2A.

The potential ability of SB0023/3 to modulate plant hormonal balance was suggested by the above-average representation of functional categories related to abscisic acid degradation and cytokinin derivative production. However, genomic-based reconstruction of bacterial phytohormone biosynthesis pathway did not support a potential for gibberellin or indole-3-acetic acid (IAA) biosynthesis, despite the presence of the complete L-tryptophan biosynthesis operon. Both IAA and gibberellin production have been reported in plant-associated *Methylobacterium* [87–89]. In contrast, MiaA, MiaB and YvdD which constitute the main genetic determinants of the tRNA-dependent pathway, were identified in SB0023/3 genome, supporting a potential for trans-zeatin biosynthesis [90]. Cytokinin biosynthesis has been also well described in members of the *Methylobacterium* genus, which are recognized for their ability to synthesize unusually high levels of cytokinins, including the most active form, trans-zeatin [89]. SB0023/3 also exhibited ACC deaminase activity with levels that did not differ significantly from those measured in the reference *M. oryzae* CBMB20, supporting a potential role of SB0023/3 in ethylene modulation. This could be relevant to plant physiology, particularly under stress conditions where ethylene accumulation can limit plant growth [91]. Overall, the phytohormonal plant growth promoting potential of SB0023/3 appears more restricted than that reported for well-characterized *Methylobacterium* PGP strains.

B-vitamins are precursors of essential cofactors involved in a wide range of enzymatic reactions related to photosynthesis, cellular respiration, amino acid and nucleic acid biosynthesis, as well as antioxidant defense mechanisms [73,92,93]. Although plants can synthesize most B-vitamins considered here, previous studies have shown that exogenous application of B-vitamins could alleviate metabolic limitations, particularly under environmental stress conditions [94]. Accordingly, thiamine, riboflavin, folate and pyridoxine have been reported to affect plant growth or stress responses, whereas more moderate effects have been suggested for exogenous application of niacin, biotin, pantothenate and cobalamin [95–100]. In plant-associated bacteria, vitamin production has been proposed as a potential plant-growth mechanism [101]. In the *Methylobacterium* genus, this trait has mainly been explored for cobalamin, which production has been reported in *M.* sp. P1-11 [102]. However, SB0023/3 genome did not support a clear *de novo* biosynthetic potential for the B vitamins investigated here. Most pathways appeared incomplete, including those for cobalamin, folate, biotin, pantothenate, riboflavin, niacin and thiamine, with only a pyridoxine salvage pathway toward pyridoxal 5’-phosphate potentially functional. Therefore, B-vitamin production is unlikely to represent a major biostimulant mechanism in *M. symbioticum* SB0023/3. However, incomplete *de novo* biosynthesis pathways do not necessarily exclude vitamin production if intermediates can be scavenged from the surrounding environment. Whether specific B-vitamin precursors required to complement the incomplete pathways of SB0023/3 are available in the plant apoplast remains however unknown.

Finally, genome mining revealed several biosynthetic gene clusters that may contribute to the biostimulant potential of SB0023/3. The siderophore-related cluster showed 71% similarity to the ochrobactin biosynthetic cluster. Ochrobactins are amphiphilic siderophores predominantly associated with bacterial membranes, and involved in iron acquisition [103]. The terpene cluster displayed 100% similarity to a characterized carotenoid biosynthetic cluster, consistent with carotenoid production commonly reported in *Methylobacterium* spp., which could support bacterial tolerance to photo-oxidative stress, and potentially contribute to the alleviation of UV-stress in plants [104].

#### Metabolic and physiological traits relevant to the plant-associated niches of SB0023/3

The carbohydrate utilization of an endophytic strain can provide insights into the ecological niches it occupies. *M. symbioticum* SB0023/3 appears to have moderate predicted capacity for carbohydrate metabolism. The absence of KEGG modules involved in pectin and sulfoquinovose degradation, together with the low representation of PLs, CEs, and CBMs in the CAZyme profile, suggests a limited predicted capacity of SB0023/3 for the utilization of plant-derived polysaccharides, as reported for other facultative methylotrophs [105]. Regarding carbohydrate-active enzymes potential, glycosyltransferases (GTs) and glycoside hydrolases (GHs) constituted the most abundant CAZymes classes in the genome of SB0023/3 strain. In particular, the GT2 and GT4 families accounted for approximatively 40% of the assigned CAZy entries. In bacterial genomes, abundant GT2 and GT4 families are frequently discussed in relation to the biosynthesis of surface-associated glycoconjugates, including exopolysaccharides, lipopolysaccharides, capsular polysaccharides, flagellar glycans or other cell envelope-related carbohydrate structures [106–108]. According to the CAZy database, GH23, GH102, GH103 and GH104 include peptidoglycan lytic transglycosylases [109], while GH24 and GH25 include peptidoglycan endo-β-1,4-N-acetylmuramidases. Together, those six families accounted for half of the identified GHs, suggesting that the hydrolytic potential of the strain is primarily oriented toward peptidoglycan remodeling and recycling, rather than the degradation and utilization of plant-derived carbohydrates.

However, it should be underlined that beyond their role in bacterial cell-wall homeostasis, peptidoglycan-remodeling enzyme can also influence plant-bacterium interactions. Peptidoglycan-derived fragments can act as microbe-associated molecular patterns (MAMPs) perceived by the plant immune receptors, thereby modulating plant immune responses [110–111]. Therefore, the repertoire of peptidoglycan-remodeling enzymes detected in SB0023/3 could potentially influence its interaction with the host immune system. Consistently, the comparative PLaBAse analysis showed an above-average representation of functions related to adaptation to the plant immune system. In contrast, categories associated with surface attachment, exopolysaccharide production, colonization and plant cell-wall degradation were underrepresented compared with the reference *Methylobacterium* strains.

Although Alessa et al. [39] previously assessed methylotrophic pathways in the CECT 9862 assembly of SB0023/3, our updated genome assembly contained more predicted CDS (5,748 compared with 5,667), justifying a re-examination of these pathways. The identification of complete Mxa/XoxF methanol and formate dehydrogenases, alongside PQQ biosynthesis and lanthanide-associated systems, confirms a fully functional methylotrophic metabolism, in which methanol oxidation generates C1 units channelled through H4F/H4MPT-dependent pathways and assimilated via the serine cycle, with the ethylmalonyl-CoA (EMC) pathway ensuring glyoxylate regeneration [112]. In contrast, pathways associated with methylamine were absent or highly incomplete, suggesting that SB0023/3 is not equipped to use methylamine as a carbon source. Facultative methylotrophy is particularly relevant in the context of phyllosphere and endophytic plant colonization, as methanol, primarily released through the demethylation of pectin in the plant cell wall, represents an important C1 carbon source on leaf surfaces, conferring a growth advantage *in situ* for methylotrophic bacteria [113–114].

The carbon utilization profile was mostly consistent with the genomic predictions and suggested that SB0023/3 preferentially uses simple carbon sources. The nitrogen utilization profile revealed metabolic responses to most of the nitrogen sources tested, with the strongest metabolic responses associated with amino acids and inorganic nitrogen sources. *M. symbioticum* SB0023/3 has been previously described as a facultative endophytic strain, colonizing intercellular spaces in host leaves [17, 66]. Thus, its carbon and nitrogen assimilation profiles appear to be consistent with its endophytic lifestyle, as soluble sugars, organic acids and amino acids represent the primary nutrient sources in the leaf apoplast [115–116]. In particular, the preferential use of organic acids and amino acids by SB0023/3 is consistent with previous phenotypic profiling of endophytic bacteria, which reported carboxylic acids and amino acids as major metabolized substrate classes [117–119]. Finally, the preference of SB0023/3 for organic acids could be consistent with previous findings in *M. extorquens* AM1, which was shown to co-consumes methanol and succinate, with methanol primarily used as an energy source, and succinate mainly providing precursor metabolites for biomass production [120].

## Conclusion

Our study contributed to resolve the debate surrounding the nitrogen-fixing capacity of *Methylobacterium symbioticum* SB0023/3, by combining genomic, phylogenetic and synteny analyses, with experimental assessments of nitrogenase activity. Overall, the lack of atmospheric nitrogen-fixation and absence of extracellular proteolytic activities support a limited contribution of *M. symbioticum* SB0023/3 to plant nitrogen nutrition. These findings are particularly relevant when considering future agronomic applications, as improving plant nitrogen nutrition has been consistently proposed as a major benefit of this strain. In contrast, SB0023/3 displayed a more relevant potential for phosphorus and sulfur mobilization. This potential could be of agronomic interest in cereal crops, where adequate P and S nutrition is required to sustain crop productivity. SB0023/3 strain could also be involved in the modulation of plant hormonal balance, as suggested by the predicted potential for cytokinin biosynthesis and the detection of ACC deaminase activity, which may also contribute to plant stress tolerance by limiting stress-induced ethylene accumulation. These biofertilizing and biostimulant traits remain to be evaluated in field conditions in order to validate the agronomic performance of SB0023/3. Altogether, the genomic and phenotypic profiling of SB0023/3 does not support a distinct plant-growth promoting profile compared with plant-associated *Methylobacterium* strains already characterized. *M. symbioticum* SB0023/3 rather appears within the functional spectrum commonly described for plant-associated methylotrophs, with metabolic requirements and predicted functions consistent with resources and constraints of the endosphere.

## Acknowledgments

The authors would like to thank Christelle Cordier (Agrene, Dijon, France) for providing the *M. symbioticum* SB0023/3 strain. We would also like to thank Jonathan Gervaix (AME platform, Microbial Ecology UMR1418, Lyon, France) and Louis Jeay (LAE, Université de Lorraine) for their help with the acetylene reduction assays performed on pure cultures, as well as Julie Genestier (LAE, Université de Lorraine) for her assistance with the enzymatic activity assays.

## Authors contribution

**Conceptualization:** Elisabeth Villard, Séverine Piutti, Sophie Slezack.

**Formal analysis:** Elisabeth Villard.

**Visualization:** Elisabeth Villard.

**Investigation:** Elisabeth Villard, Aude Fauvet, Catherine Henault.

**Methodology:** Elisabeth Villard, Catherine Henault, Séverine Piutti, Sophie Slezack.

**Supervision :** Séverine Piutti, Sophie Slezack.

**Funding acquisition:** Séverine Piutti, Sophie Slezack.

**Writing – original draft:** Elisabeth Villard.

**Writing – review & editing:** All authors have read and approved the final manuscript version.

## Supporting informations

**Figure S1. Distribution of COG functional categories in SB0023/3 genome.**

(TIFF)

**Figure S2. KEGG functional distribution of SB0023/3 genome.**

(TIFF)

**S1 Appendix. Temperature-dependent growth kinetics of SB0023/3 strain.**

(PDF)

**S1 Data. Underlying data for functional genomic and phenotypic analyses of SB0023/3 strain.** Excel spreadsheet containing in separate sheets the Tables S1–S27, providing the underlying data for functional genomic and phenotypic analyses of SB0023/3.

(XLSL)

**S2 Data. Underlying data for BIOLOG PM1 and PM3 Phenotype Microarrays and temperature-dependent growth kinetics analyses of SB0023/3 strain.** Excel spreadsheet containing in separate sheets the Tables S28–S34, providing the underlying data for BIOLOG PM1 and PM3 Phenotype Microarrays and temperature-dependent growth kinetics analyses of SB0023/3.

(XLSL)

