## Supplementary material for "Insights into the functional and metabolic potential of *Methylobacterium symbioticum* SB0023/3 through integrated genomic and phenotypic analyses": S1 Appendix

**S1 Appendix. Temperature-dependent growth kinetics of SB0023/3 strain.**

Bacterial inoculants are considered promising alternative to conventional synthetic fertilizers. However, their effectiveness under field conditions still remains highly variable, partly due to fluctuating environmental conditions such as temperature. Indeed, temperature strongly influence bacterial growth dynamics, thereby influencing their ability to colonize the host plant especially when applied to the leaf surface. However, the first step for the realization of plant growth promoting effects by bacterial inoculants is a successful colonization. Understanding how temperature variations might influence the growth of *Methylobacterium symbioticum* SB0023/3, a bacterial inoculant applied by foliar spraying on the aerial parts of plants, may be essential for explaining its variable performance.

**Temperature-dependent growth assays and kinetic analysis**

After 48 h growth in AMS medium, bacterial cultures were adjusted to OD_600_ of 1. Then, 20 µL were used to inoculate 180 µL of fresh AMS medium in 96-well microplates (final volume 200 µL). For each treatment, five biological replicates were performed. Plates were incubated in the microplate reader (Synergy HT, Bio Tek Instruments) at different temperatures (20, 25, 28 and 35°C) under continuous orbital shaking (instrument-defined setting). Bacterial growth was monitored by measuring OD_600_ values in each well every 30 minutes over 96 hours. Growth parameters of temperature-dependent growth kinetics were estimated in R using the package growthrates. The mean absorbance of blank wells was subtracted from all experimental wells. Raw OD_600_ values measured with the microplate reader were converted to equivalent 1-cm cuvette OD_600_ values using the linear transformation: y = 2.8756 x - 0.0199. Five technical replicates were averaged for each biological replicate. Growth curves were fitted using a non-parametric smoothing spline approach implemented in the function fit_spline, according to Kahm et al*.* [**61**]. Maximum growth rate (µmax) was determined as the maximum value of the first derivative of the fitted spline. Maximum optical density (ODmax), lag phase duration (λ) and area under the growth curve (AUC) were calculated from the smoothed growth curves.

**Effect of temperature on the growth kinetics of SB0023/3 strain**

Temperature-dependent growth kinetics of SB0023/3 strain were assessed between 20 and 35°C. The corresponding growth curves and derived growth parameters are shown in Fig A and Fig B, respectively. Temperature significantly influenced all growth parameters determined using model-free splines (Table A). While an overall effect on lag phase duration was suggested (n = 20, χ2 = 9.66, df = 3, p = 0.022), post-hoc comparisons revealed no significant differences between temperatures (p > 0.05). In contrast, maximum growth rates increased significantly between each tested temperature, reaching their highest value at 35°C (n = 20, F = 498.2, p < 0.001). Similarly, maxOD and AUC values were significantly higher at 28°C and 35°C compared to 20°C and 25°C (p < 0.001). Overall, the optimal growth temperature was found to be 35°C, characterized by the shorter lag phase, the highest µmax, and the maximal biomass accumulation, reflected by maxOD and AUC.

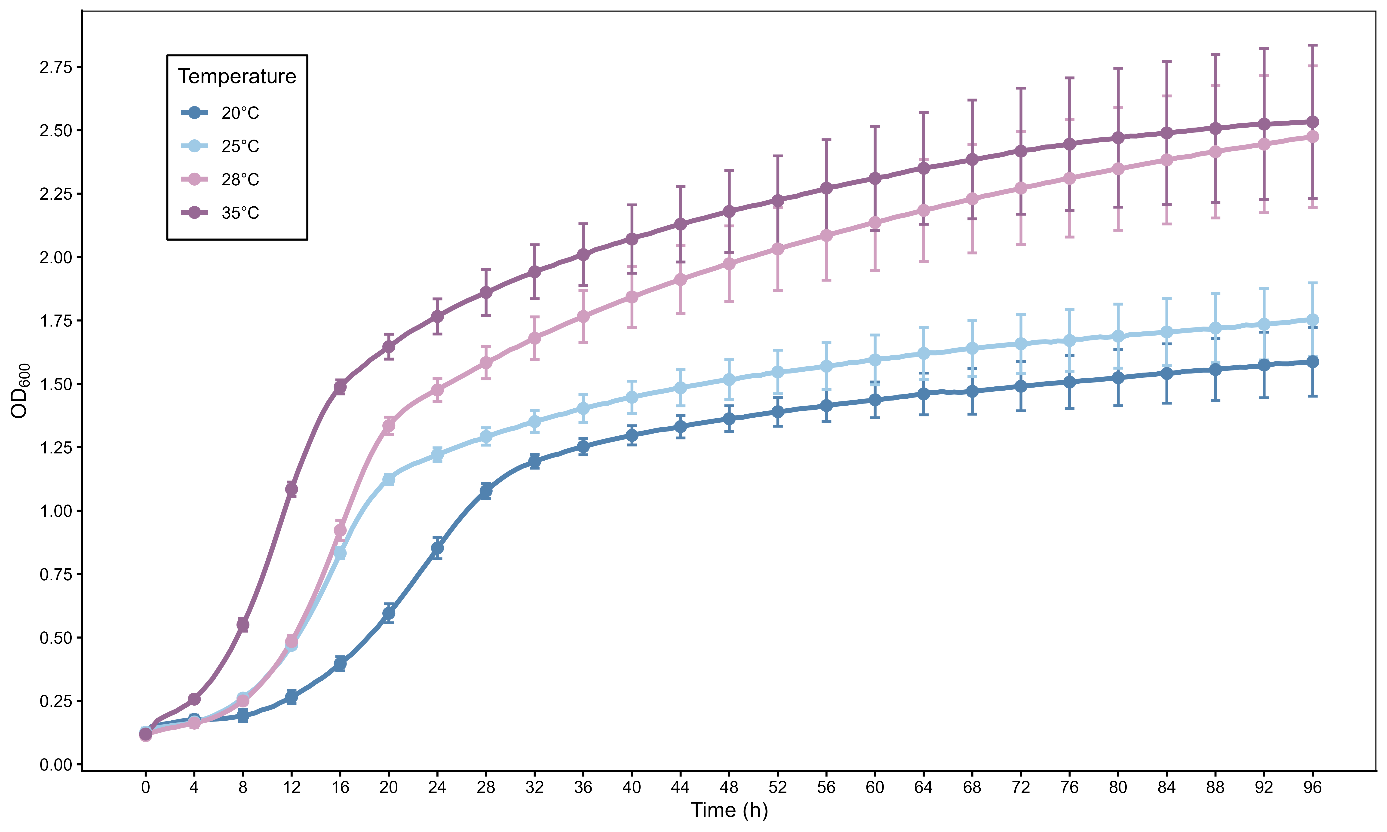

**Fig A. Temperature-dependent growth kinetics of SB0023/3 strain**. Growth curves of SB0023/3 at 20, 25, 28 and 35°C monitored by OD_600_. Data represent mean ± SD of five independent biological replicates (n = 5), with technical replicates averaged within each biological replicate. Error bars are shown at 4-h intervals for clarity.

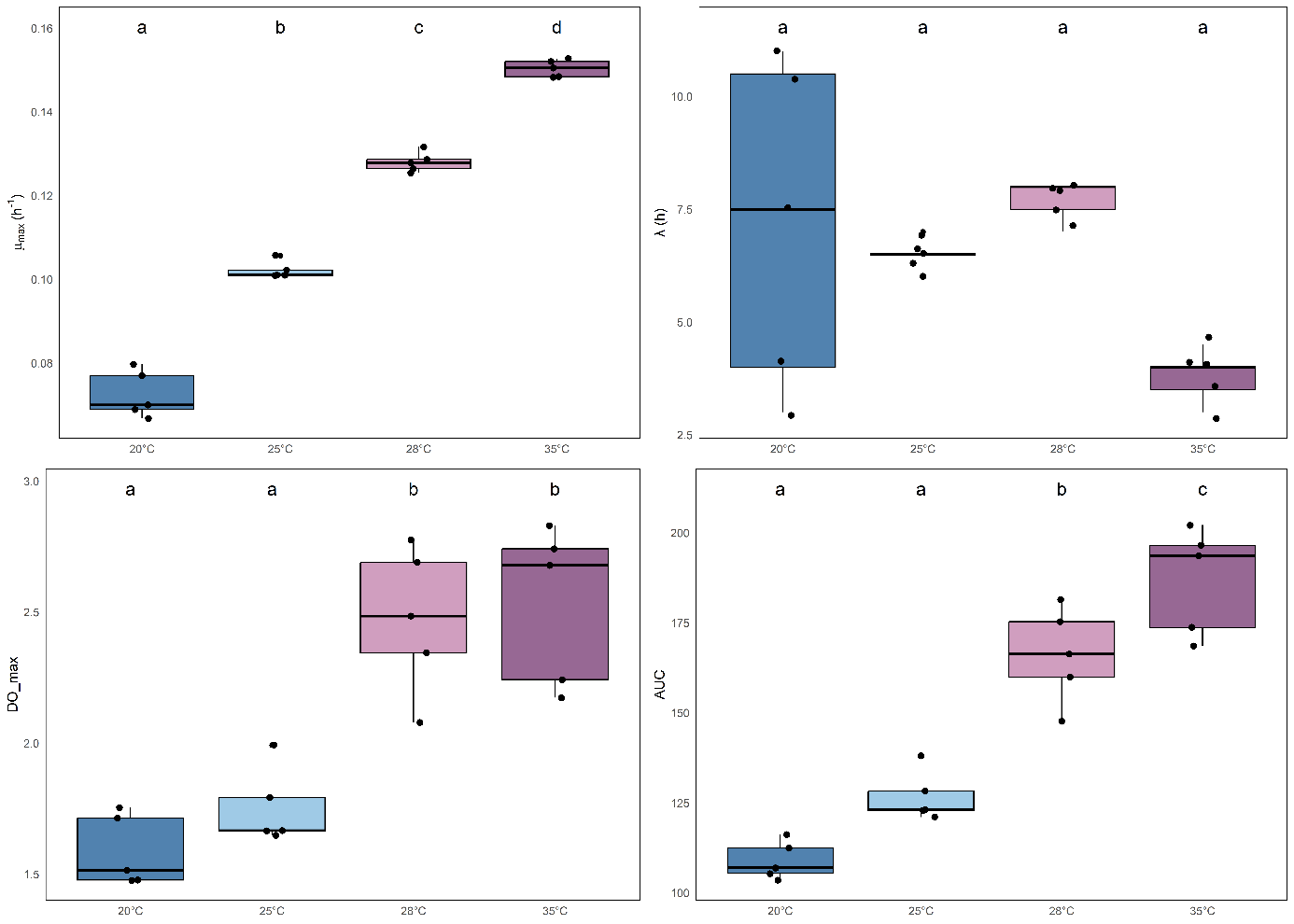

**Fig B. Effect of temperature on the growth parameters of SB0023/3 strain**. Maximum specific growth rate (µmax), lag phase duration (λ), maximum optical density (ODmax) and area under the curve (AUC) were determined from growth curves obtained at 20, 25, 28 and 35°C. Individual dots represent individual biological replicates (n = 5), with technical replicates averaged within each biological replicate. Different letters indicate significant differences between temperatures for each growth parameter.

**Table A. Temperature-dependent growth parameters of SB0023/3 strain.** Means ± standard deviation of growth parameters determined using model-free splines, for the four temperatures. For each column, different letters indicate a significant difference between temperatures (ANOVA, p-value < 0.05 with Tukey's adjustment). λ : lag phase duration (h); µmax: maximum specific growth rate (h^-1^); maxOD: maximum OD (OD600); AUC: area under the curve (OD600.h^-1^).

| **Temperature** | **λ** | **μmax** | **maxOD** | **AUC** |
| --- | --- | --- | --- | --- |
| 20°C | 7,2 ± 3,7^a^ | 0,072 ± 0,006^a^ | 1,59 ± 0,14^a^ | 108,9 ± 5,3^a^ |
| 25°C | 6,5 ± 0,4^a^ | 0,102 ± 0,002^b^ | 1,75 ± 0,15^a^ | 126,7 ± 6,9^a^ |
| 28°C | 7,7 ± 0,4^a^ | 0,128 ± 0,002^c^ | 2,47 ± 0,28^b^ | 166,1 ± 13,2^b^ |
| 35°C | 3,8 ± 0,6^a^ | 0,150 ± 0,002^d^ | 2,53 ± 0,30^b^ | 186,9 ± 14,9^c^ |

**Perspectives**

Temperature can represent a key environmental factor shaping the ecological competence of phyllospheric bacterial strains. In this study, SB0023/3 grew throughout the 20 – 35°C range tested, with the highest growth performance observed at 35°C. This relatively broad thermal range may be relevant to its use on crops exposed to contrasting temperature conditions during inoculation. Indeed, the enhanced growth performances of SB0023/3 at higher temperatures could promote its establishment and metabolic activity under the conditions encountered on warm-season crops (i.e., maize), contrasting with its application on cool-season crops (i.e., winter wheat).
