## Supplementary figures and images for "Insights into the functional and metabolic potential of *Methylobacterium symbioticum* SB0023/3 through integrated genomic and phenotypic analyses"

### Supplementary Fig 1

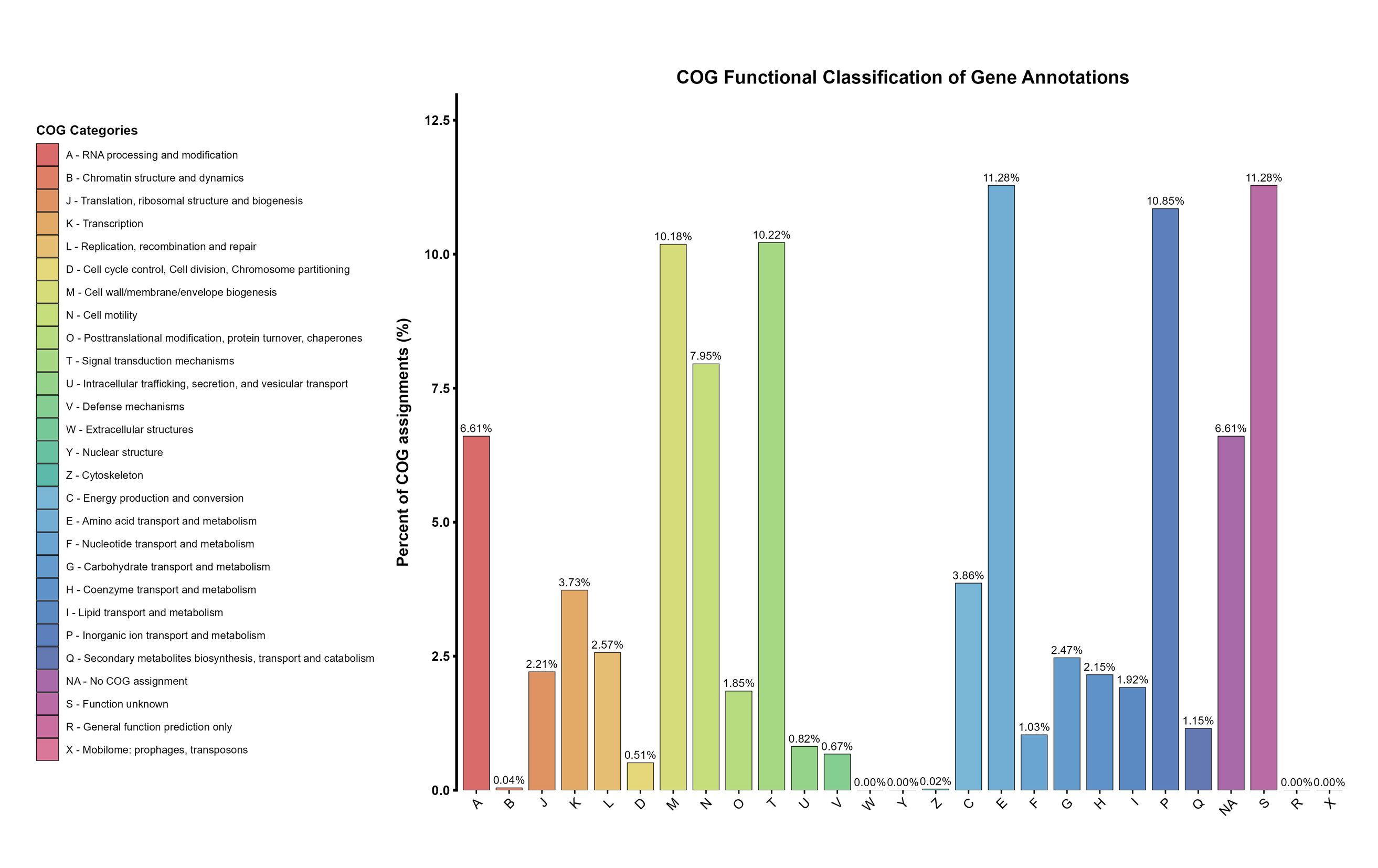

### Supplementary Fig 2

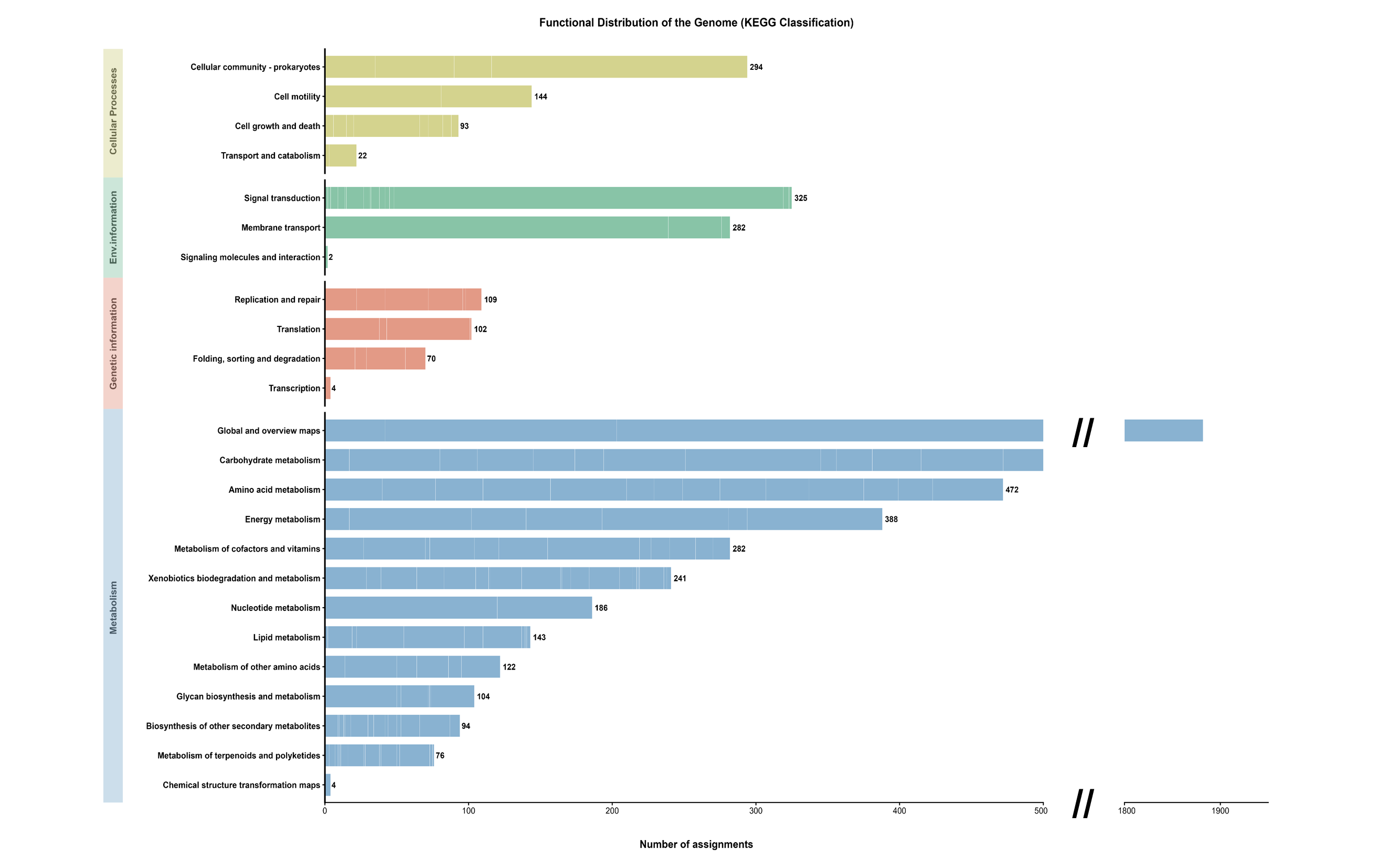
